# A reference-anchored framework for developmental benchmarking of human cardiac organoids

**DOI:** 10.64898/2026.12.03.771173

**Authors:** Yashi Li, Aleksandra Kostina, Huaxiao Yang, Aitor Aguirre, Xinrui Wang, Zhen Ma

## Abstract

Human cardiac organoids (cardioids) provide promising models for studying human heart development, yet differences in differentiation strategies and cellular composition complicate systematic assessments of their developmental fidelity. Here, we established an integrated cardioid atlas comprising 13 cardioid models and constructed a human fetal heart reference atlas spanning post-conception weeks 5–17. Using stage-stratified reference states and a donor-held-out reference strategy, we unified these two atlases into one framework to evaluate cellular identity, developmental state coverage, and transcriptomic similarity across cardioid models. Our analysis revealed substantial heterogeneity in cardiovascular cell composition, chamber specification, and maturation across differentiation protocols. Despite transcriptomic similarities to corresponding fetal populations, cardioid cardiomyocytes exhibited persistent maturation deficits, particularly within the ventricular lineage. Together, the reference-anchored framework with cross-atlas analysis provides a systematic resource for benchmarking human cardioids, identifying persistent developmental limitations, and guiding future improvements in cardiac organoid engineering.

## INTRODUCTION

The human heart is a complex, four-chambered organ comprising the left and right atria and ventricles, separated by septa and valves. The walls of each chamber consist of three distinct layers—the endocardium, myocardium, and epicardium—containing specialized cell populations that support region-specific functions. The formation of this intricate architecture begins during embryonic development, when progenitor cells from the first and second heart fields contribute to the primitive heart tube, which subsequently undergoes looping, chamber formation, and septation^1^. Additional cell lineages, including the proepicardium and cardiac neural crest, contribute to the formation of the epicardium, cardiac mesenchyme, and outflow tract^2^. Recent single-cell transcriptomic studies of the developing human heart have revealed the emergence and diversification of cardiovascular cell populations across developmental stages, providing increasingly comprehensive maps of human cardiac development^3–6^. These human fetal heart datasets provide a valuable reference for benchmarking the developmental fidelity and cellular complexity of in vitro cardiac models.

Human cardiac organoids, or cardioids, are generated by directing pluripotent stem cells (PSCs) toward cardiac differentiation in three-dimensional (3D) cultures, partially recapitulating the cellular organization and morphogenetic processes of human heart development. Advances in cardioid engineering have focused on expanding cardiovascular cell diversity, establishing region-specific chamber identities, promoting chamber morphogenesis, and improving tissue maturation^7–9^. For example, morphogens, extracellular matrices (ECMs), and geometric confinement have been employed to guide chamber specification, epicardial development, and vascularization^10–15^. Other approaches incorporate additional embryonic lineages, including gut endoderm, hepatic progenitors, hematopoietic cells, and neural crest cells, to better capture the contributions of non-cardiac cell populations to heart development^16–18^. More recently, cardiac assembloids have been generated by combining region-specific organoids to model multiple embryonic heart compartments, including the left and right ventricles, atria, outflow tract, and atrioventricular canal^19,20^. Although these approaches have established major cardiac cell identities, substantial differences remain in cellular maturation and subtype diversity across models, highlighting the need for systematic benchmarking against human developmental references.

Single-cell transcriptomics has been used to characterize the cellular diversity of self-organizing cardioids, track their emergence during differentiation, and compare their transcriptional identities with corresponding cell populations in the human fetal heart. However, existing studies often rely on different reference datasets, cell annotations, and maturation criteria, limiting direct comparisons across different cardioid models. Moreover, transcriptomic fidelity is typically evaluated at the level of broad cell types, potentially overlooking differences in finer developmental states and region-specific subpopulations. A standardized reference framework is therefore needed to systematically compare differentiation protocols and position individual cardioid models along the trajectory of human heart development. Although integrated single-cell atlases have been established for neural and endoderm-derived organoid systems^21,22^, a comparable cross-model atlas and developmental reference framework for human cardioids remains lacking.

Here, we established an integrated single-cell transcriptomic framework for systematically benchmarking human cardioids against human fetal heart development. To provide a consistent developmental reference, we first constructed a human fetal heart atlas spanning post-conception weeks 5–17, resolving cardiac cell populations into stage-stratified cell states. These reference states enabled standardized annotation and evaluation of cardioid cells through cross-atlas integration. We then established an integrated human cardioid atlas comprising 455,173 cells from 58 samples across 13 cardioid datasets^7–20^. Next, we evaluated transcriptomic fidelity within a shared space encompassing human fetal hearts and cardioids, enabling systematic comparisons of cell-state coverage and cardiomyocyte maturation relative to human fetal heart development. Using this framework, we identified a persistent maturation deficit in ventricular cardiomyocytes, particularly in pathways associated with mitochondrial metabolism. Rather than a broad deficiency in oxidative metabolism, our analysis revealed more specific limitations in fatty acid transport and metabolic substrate regulation for cardioid cardiomyocyte maturation. Together, this study establishes a reference-anchored benchmarking framework for evaluating cellular identity, developmental fidelity, and cardioid maturation, providing a foundation for identifying limitations in existing cardioid models and guiding future advances in cardioid engineering.

## RESULTS

### Constructing a human fetal heart reference atlas

To establish a consistent developmental reference for cardioid cells, we first constructed an integrated single-cell atlas of the human fetal heart based on four published datasets^3–6^. After quality control, the atlas comprises 243,109 cells (**Supplementary Fig. 1a**) from 67 samples and 35 donors (**Supplementary Table 1**), spanning post-conception weeks (**PCW**) 5–17 (**Supplementary Fig. 2c**). To identify an optimal integration strategy, we compared the unintegrated data with five integration methods across seven configurations^23–27^ (**Supplementary Fig. 1b**). Integration performance was evaluated using scIB^28^, with the original cell annotations from the source publications serving as reference labels (**Supplementary Fig. 1c**). Across four independent subsampling runs, scVI consistently achieved the highest aggregate integration score and was the only top-ranked method for both batch correction and biological conservation. The resulting embedding preserved distinct cell lineages while effectively mixing cells across source datasets and developmental stages (**Fig. 1a – d).**

**Figure 1.**
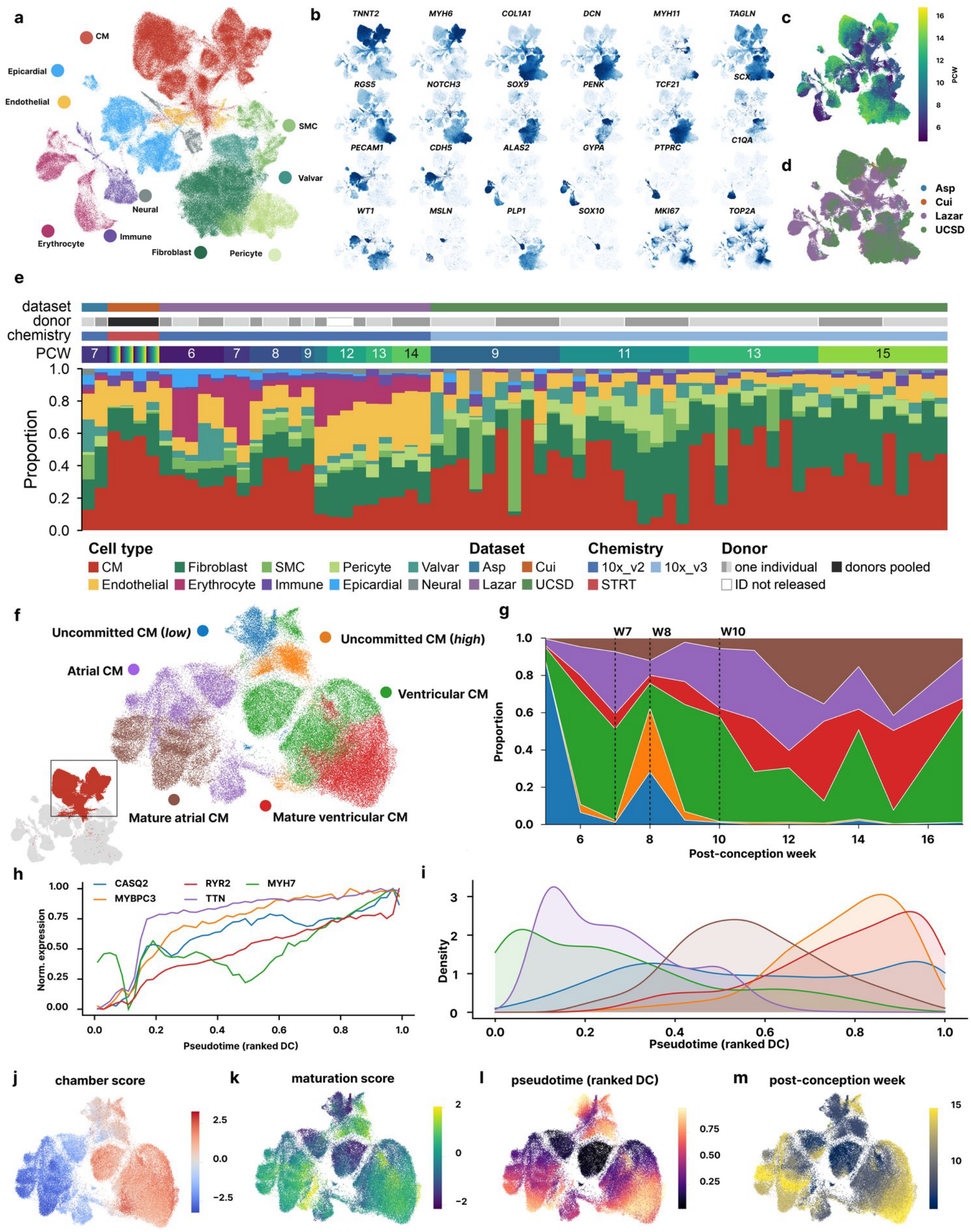
An integrated human fetal heart reference atlas spanning post-conception weeks 5–17. (**a)** UMAP embedding of the integrated reference atlas with cell-type annotations. (**b**) Feature plots showing the expression of canonical lineage markers across the same UMAP embedding. UMAP embeddings colored by (**c)** post-conception week (PCW) and (**d)** source dataset. (**e**) Cell-type composition of individual samples ordered by dataset and PCW. (**f**) UMAP embedding of the cardiomyocyte (CM) subtypes with different maturation level. (**g**) Stacked area plot showing the relative proportions of the six CM subtypes across developmental ages. Vertical dashed lines indicate the three PCWs (7, 8 and 10) associated with the largest within-dataset changes in subtype composition. (**h**) Expression trajectories of five representative maturation genes (*CASQ2*, *MYBPC3*, *RYR2*, *TTN* and *MYH7*) along diffusion component-based pseudotime. (**i**) Pseudotime density distributions of the six CM subtypes. UMAP embeddings of the CM subtypes colored by (**j)** chamber identity score, (**k)** maturation score, (**l)** pseudotime and (**m)** PCW.

Following scVI integration, cells were clustered and annotated using canonical marker genes (**Fig. 1b and Supplementary Fig. 2a)**. Original annotations from the source datasets were withheld during annotation and only used for subsequent validation. We identified ten major cell populations, comprising cardiomyocytes, fibroblasts, endothelial cells, smooth muscle cells, pericytes, erythrocytes, valvar cells, immune cells, epicardial cells, and neural cells. Cardiomyocytes constituted the largest population overall, followed by fibroblasts and endothelial cells (**Fig. 1e**). Across the developmental stages, the relative abundance of stromal populations increased, whereas that of epicardial cells decreased (**Supplementary Fig. 2b**). These trends are consistent with epicardial epithelial-to-mesenchymal transition, a developmental process known to contribute to the emergence of cardiac fibroblasts and other mesenchymal populations in the heart^29,30^.

Focusing on the fetal cardiomyocytes, we characterized their chamber-specific identities and their maturation levels. Further subclustering identified six cardiomyocyte subpopulations, including four with defined chamber identities (ventricular, mature ventricular, atrial, and mature atrial) and two with uncommitted chamber identities but distinct maturation levels (**Fig. 1f and Supplementary Fig. 3a, b**). The proportions of mature cardiomyocyte subpopulations increased across PCW developmental stages in both atrial and ventricular lineages (**Fig. 1g**). To characterize developmental progression, we applied diffusion map analysis to infer cardiomyocyte pseudotime trajectories^31^. Sarcomeric and excitation–contraction coupling genes, including TTN, MYBPC3, CASQ2, RYR2, and MYH7, exhibited coordinated increases in expression along pseudotime (**Fig. 1h**). Mature ventricular cardiomyocytes emerged substantially later than mature atrial cardiomyocytes along the pseudotime (**Fig. 1i**). Across the pooled cardiomyocyte population with different chamber identities, pseudotime was positively associated with both gene-based maturation scores and PCW developmental ages (**Fig. 1j–m**). Together, this integrated human fetal heart atlas resolves cardiomyocyte chamber identities and maturation states across developmental stages, providing a unified reference for annotating cardioid-derived cells and evaluating their transcriptomic fidelity to the developing human heart.

### Resolving chamber identities on integrated human cardioid cell atlas

To systematically characterize cellular diversity across cardioid models, we assembled 13 published scRNA-seq datasets (P1–P13), comprising 455,173 cells from 58 samples, into an integrated human cardioid atlas^7–20^ (**Supplementary Table 2**). These datasets represent diverse differentiation strategies and model systems, including micropatterned cardioids, epicardioids, and assembloids. We implemented a three-step integration pipeline (**Fig. 2a**). First, we projected cardioid cells onto our established stage-stratified human fetal heart reference using the reference similarity spectrum (**RSS**)^32^. Second, we applied Snapseed for preliminary marker-based hierarchical cell type annotation, followed by manual curation using canonical marker genes. Finally, we integrated the cardioid datasets using the unsupervised scVI method. To evaluate integration performance, we compared four methods: Harmony, scVI, scANVI, and scPoli, against unintegrated data, with original labels withheld during integration (**Supplementary Fig. 4a, b**). scVI and scANVI achieved higher integration scores than Harmony and scPoli (**Supplementary Fig. 4c**). We selected scVI over scANVI for its unsupervised learning approach, and consistency with the integration strategy used for the human fetal heart reference.

**Figure 2.**
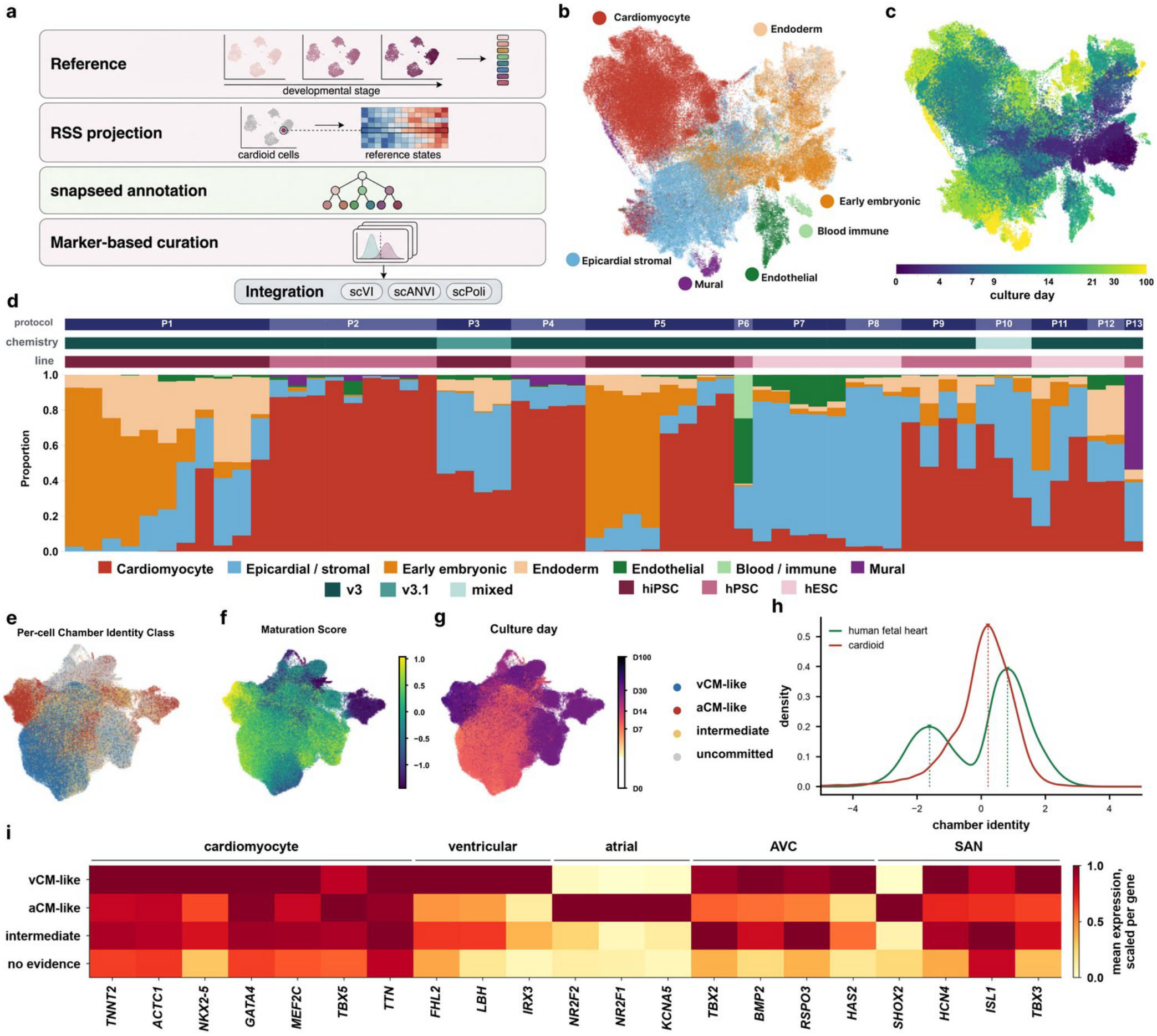
An integrated single-cell human cardioid atlas. **(a)** Schematic of the cell-type annotation and atlas integration workflow. UMAP embeddings of the integrated cardioid atlas with **(b)** seven major cell lineages and **(c)** culture day. **(d)** Cell-lineage composition of individual cardioid samples ordered by studies (P1 – P13) and culture timepoint. UMAP embeddings of the cardiomyocyte (CM) population with **(e)** per-cell chamber identity, **(f)** maturation score and **(g)** culture day. Cardiomyocytes are classified into four groups: ventricular-like (vCM-like), atrial-like (aCM-like), intermediate and uncommitted. **(h)** Cardiomyocyte distribution across atrial and ventricular identity for both human fetal heart reference and cardioid atlas. **(i)** Gene expression heatmap for pan-cardiomyocyte, ventricular, atrial, atrioventricular canal (AVC) and sinoatrial node (SAN) markers across the four cardioid cardiomyocyte classes.

The integrated cardioid atlas resolved seven major cell populations across differentiation Day 0 – 100: cardiomyocytes, epicardial–stromal cells, endothelial cells, mural cells, blood and immune cells, early embryonic cells, and endodermal cells (**Fig. 2b, c and Supplementary Fig. 5a, b**). Cellular composition varied substantially across studies, with cardiomyocytes representing 2.5% to 93% of total cells (**Fig. 2d**). Populations outside the major cardiovascular lineages accounted for 67% and 51% of cells in P1 and P5, respectively, reflecting the inclusion of early differentiation time points in these studies. The early embryonic population primarily comprised PSCs and primitive streak-like cells at early mesoderm induction stages. In addition, foregut cells and hepatic progenitors have been reported in cardioids generated by several different differentiation protocols^13,14,16^.

Distinguishing atrial from ventricular cardiomyocytes in cardioids remains challenging because several commonly used atrial markers, including MYL7, MYH6, and NPPA, are also expressed in immature ventricular cardiomyocytes. To better characterize chamber identities among the 192,328 cardiomyocytes in the integrated cardioid atlas, we developed a cell-level chamber identity scoring approach using reference-validated markers, rather than assigning a uniform chamber identity to all cells within a subcluster (**Fig. 2e and Supplementary Fig. 5c**). First, we evaluated the cardiomyocyte populations in the two human fetal heart datasets (Cui^4^ and UCSD^5^) with anatomical chamber information (**Supplementary Figure 5d**) and assessed canonical chamber-specific genes independently within individual donors. We identified six genes with the largest donor-averaged discrimination between atrial (NR2F2, NR2F1, and KCNA5) and ventricular (FHL2, LBH, and IRX3) cardiomyocytes (**Supplementary Fig. 5e**). Using this marker panel, we calculated a chamber identity score for each cardiomyocyte and classified cells into four categories. vCM-like and aCM-like cells accounted for 35.8% and 18.2% of cardiomyocytes, 21.9% were intermediate and 24.1% uncommitted (**Fig. 2e, i**). Chamber identity composition varied substantially across cardioid models, with P2 exhibiting the highest proportion of vCM-like cells (64.8%) and P13 with the highest of aCM-like cells (63.1%) (**Supplementary Fig. 5f**). We also observed that chamber identities became more prominent with higher maturation level and culture duration (**Fig. 2f, g**). Human fetal cardiomyocytes exhibited a bimodal distribution with two distinct peaks. In contrast, cardioid cardiomyocytes displayed a broader, unimodal distribution, suggesting greater overlap between atrial and ventricular transcriptional programs (**Fig. 2h and Supplementary Fig. 5g**).

### Assessing developmental fidelity in a cross-atlas shared transcriptomic space

To systematically benchmark individual cardioid studies against the human fetal heart, we established a unified framework that allows projecting each cardioid model into a reference space with defined cell states (**Fig. 3a**). We first established a common reference space with 193 stage-stratified cell states using half of the fetal heart donors. The other half held-out fetal heart cells served as an independent calibration set to establish reference-based benchmarks for evaluating cardioid developmental similarity and cell-state representation. Specifically, inter-donor variation from the held-out fetal cells in the shared 193-dimensional similarity space defined a reference-derived threshold for assessing developmental similarity of the cardioid cells. In parallel, the relative abundance of each cell state in the held-out fetal samples provided the normalization baseline for quantifying the number of reference states covered by each cardioid model.

**Figure 3.**
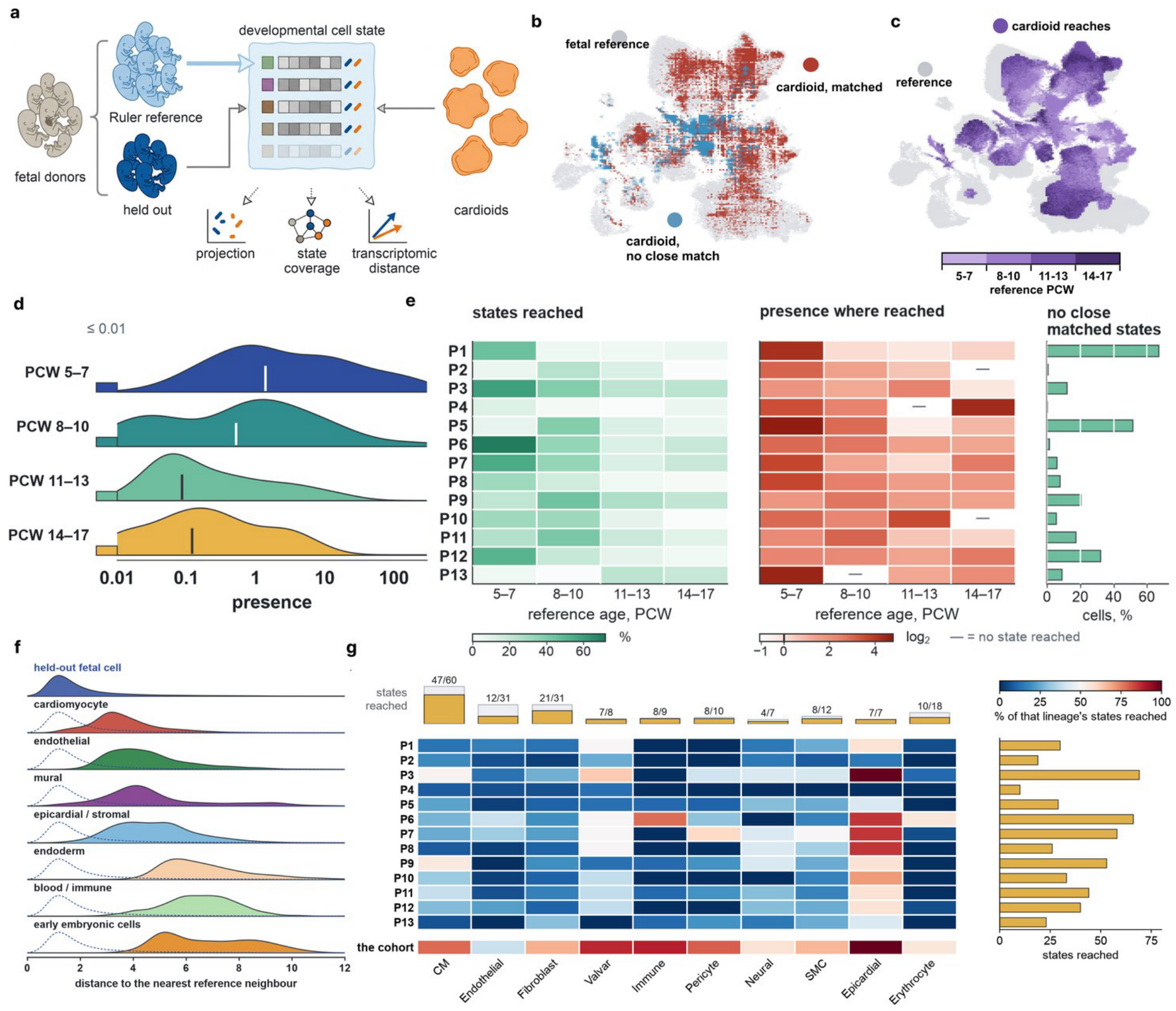
A shared transcriptomic space for cardioid benchmarking. **(a)** Schematic of the donor-splitting and reference-based benchmarking framework for evaluating cardioid cell-state identity, developmental coverage and transcriptional divergence. **(b)** UMAP embedding of fetal reference and cardioid cells in the joint reference space. **(c)** Fetal reference states at different developmental windows reached by cardioid cells. **(d)** The distribution of presence scores across reference states within each of the four developmental windows. **(e)** Heatmaps showing the percentage of covered reference states (left) and the relative presence of cardioid cells within the covered states (middle) across 13 cardioid models and four developmental windows. Horizontal bars (right) indicate the percentage of cardioid cells without a close match in the reference atlas for each model. **(f)** The distribution of distances to the nearest reference cell for seven cardioid lineages. **(g)** Heatmap showing the percentage of reference states reached by each cardioid model across ten reference cell types. The upper bar plots indicate the number of reference states reached relative to the total number of states for each cell type, and horizontal bars on the right indicate the total number of reference states reached by each cardioid model.

All the cardioid models together covered 132 of the 193 fetal heart reference states, but the coverage of these cell states varied across PCW stages (**Fig. 3b, c**). The cardioid models together represented 46 of the 51 reference states in the earliest developmental window (PCW 5–7) but only 31 of 52 in the latest (PCW 14–17) (**Fig. 3d**). Among individual models, P3 cardioids exhibited the broadest developmental coverage, whereas P4 cardioids showed the lowest coverage (**Fig. 3e**). Interestingly, despite limited overall coverage, P4 cardioids exhibited the highest presence values for PCW 14–17 states, indicating preferential enrichment of late developmental populations rather than broad representation of fetal heart development. Developmental coverage and transcriptomic similarity also varied substantially across cell lineages. Cardiomyocytes exhibited the greatest transcriptomic similarity to the fetal heart reference, followed by endothelial and fibroblastic cells (**Fig. 3f**). In contrast, endodermal and early embryonic cells showed substantial transcriptomic divergence, due to their lack of corresponding populations in the fetal heart reference. All seven epicardial reference states were reached in the cardioids (7/7), compared to only 12 of 31 endothelial states as the least covered cell lineage (**Fig. 3g**). For the immune cells and erythrocytes that were largely absent from most cardioid models, P6 blood-generating cardioids were the only model to represent these populations but captured most of their corresponding reference states.

### Benchmarking cardioid cardiomyocyte maturation

Cardiomyocytes in the human fetal heart reference were resolved into 60 distinct cell states, with clear separation between atrial and ventricular lineages (**Fig. 4a, c**). Of these, 47 states were collectively covered by cardiomyocytes across all cardioid models (**Fig. 4b**). To assess model-specific coverage, we projected cardiomyocytes from each cardioid model onto the fetal heart reference map (**Fig. 4d and Supplementary Fig. 6a**), with P3 and P9 covering the greatest number of reference cardiomyocyte states, whereas P4, P8, and P13 exhibited the most limited coverage. Both atrial-like and ventricular-like cardioid cardiomyocytes exhibited substantial transcriptomic distances from their nearest fetal heart counterparts (**Fig. 4e**). Stratifying reference states by chamber identity and maturation status revealed that mature ventricular cardiomyocytes had the lowest coverage across cardioid models (**Fig. 4f and Supplementary Fig. 6c**). Notably, P4 was the only protocol showing increased coverage from immature to mature cardiomyocyte states (**Supplementary Fig. 6b**). Further analysis across developmental stages revealed that none of the cardioid models covered mature ventricular states corresponding to PCW 15 (**Fig. 4g**). When mapped onto the developmental reference, cardiomyocytes from all cardioid models predominantly aligned with states corresponding to PCW 9–13 (**Fig. 4h**).

**Figure 4.**
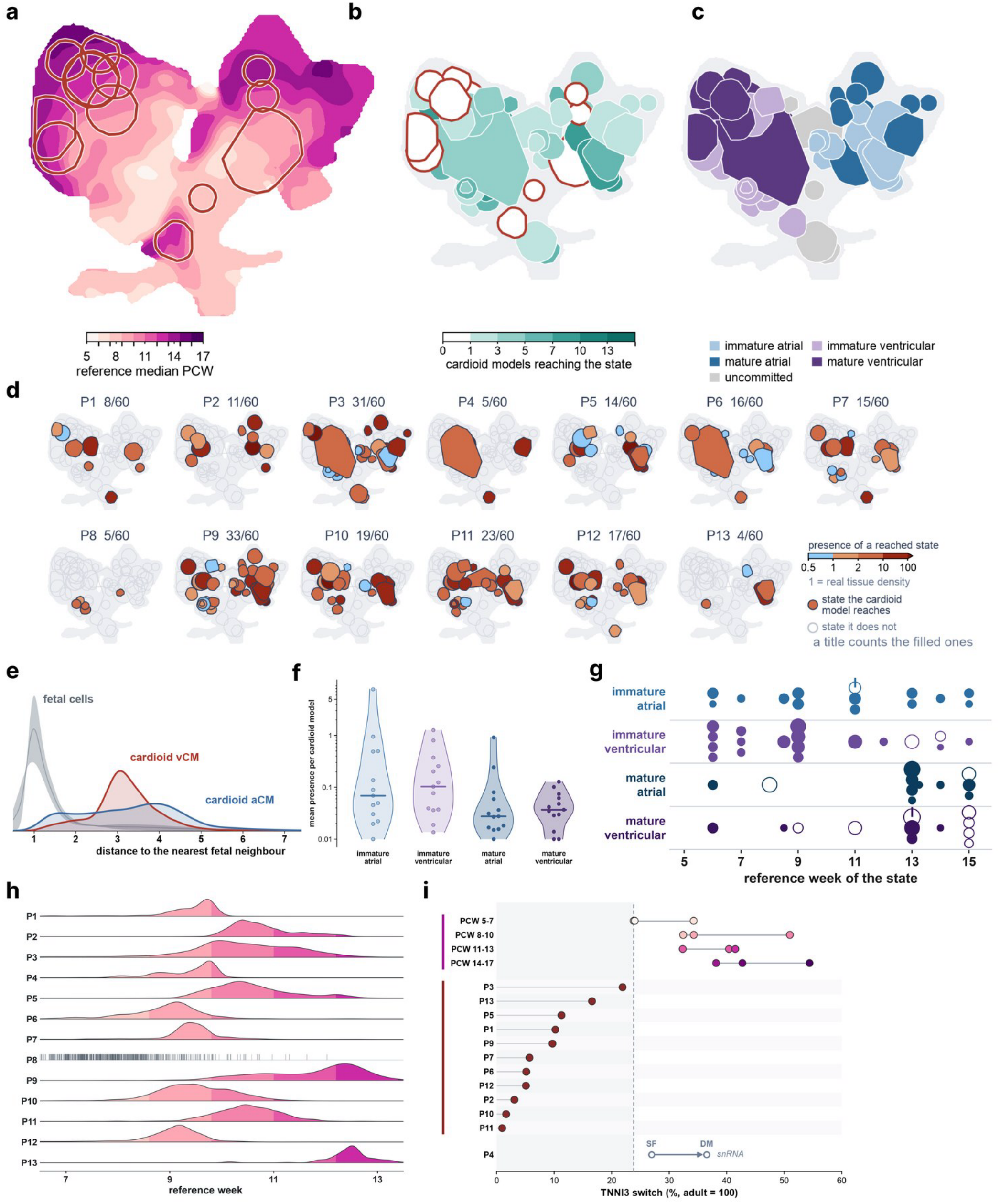
Cardiomyocyte cell state projection and developmental alignment. Cardiomyocyte reference map with 60 cell states, colored by **(a)** the median PCW of each state, **(b)** reached cell states by cardioids, and **(c)** different cardiomyocyte subtypes. **(d)** Cardiomyocyte cell states reached by each cardioid model, colored by their presence relative to primary fetal heart. **(e)** Density distributions of the distance from cardioid atrial-like and ventricular-like cardiomyocytes to their nearest fetal cardiomyocyte neighbors. **(f)** Mean presence of reference cardiomyocyte states reached by cardioid models. **(g)** Dot plot showing the cardiomyocyte states associated with median reference week. Filled circles indicate states reached by at least one cardioid model, whereas open circles indicate states not reached by any model. **(h)** The developmental ages of the cardiomyocyte reference states reached by each cardioid model. **(i)** Troponin I isoform switch relative to adult human heart data across fetal reference windows and cardioid models. P4 cardioid model (single-nucleus RNA sequencing) was compared between SF (standard medium) and DM (directed-maturation medium) from the same study.

To independently assess cardiomyocyte maturation, we quantified the cardiac troponin I isoform switch, *TNNI3*/(*TNNI1* + *TNNI3*), normalized to the adult human ventricular reference (**Fig. 4i**). Eleven cardioid models exhibited isoform-switch ratios lower than the earliest fetal reference at PCW 5. Moreover, ventricular-like cardiomyocytes exhibited lower isoform-switch ratios than their atrial-like counterparts in most cardioid models (**Supplementary Fig. 6d**). P4 showed a relatively high isoform-switch ratio comparable to fetal cardiomyocytes and was the only model exhibiting comparable ratios between atrial-like and ventricular-like populations. However, P4 was also the only protocol analyzed using single-nucleus RNA-seq, which may confound direct comparisons of transcript detection and isoform-switch ratios with other cardioid models. Together, these findings reveal persistent cardiomyocyte maturation deficits across cardioid models, particularly within the ventricular lineage, as evidenced by limited coverage of mature ventricular reference states and incomplete troponin I isoform switching.

To investigate the transcriptional mechanisms underlying impaired cardiomyocyte maturation, we compared differential gene expression between cardioid and fetal heart cardiomyocytes separately for ventricular and atrial populations (**Fig. 5a**). We identified 230 genes significantly downregulated in both populations, with an additional 160 genes specifically downregulated in vCM-like cells compared with only 23 in aCM-like cells. Genes downregulated in cardioid ventricular cardiomyocytes were primarily associated with cell cycle regulation, fatty-acid metabolism, and ventricular identity (**Fig. 5b**). Focusing on fatty-acid metabolism, we found that the expression of β-oxidation enzyme genes (26 of 28) was comparable to those in fetal ventricular cardiomyocytes, whereas genes involved in fatty-acid uptake and metabolic regulation, including *CD36*, *LPL*, *CPT1A*, *CPT1B*, and *PDK4*, were substantially reduced (**Fig. 5c**). Mapping these transcriptional differences onto the fatty-acid metabolic pathway revealed that the deficiencies were concentrated in fatty-acid uptake, mitochondrial transport, and regulation of metabolic substrate utilization, while downstream β-oxidation enzyme expression was largely preserved (**Fig. 5d, e**).

**Figure 5.**
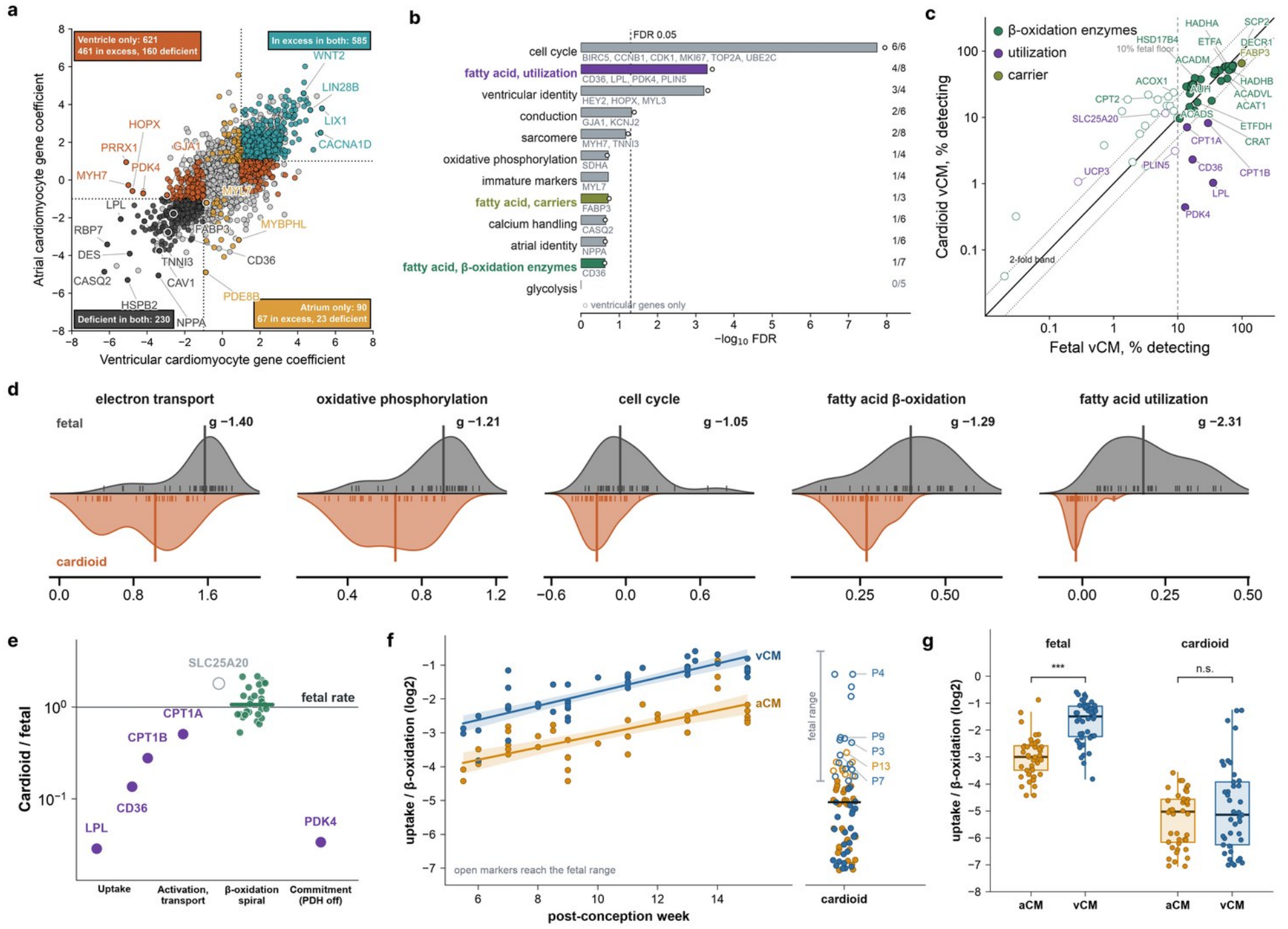
Molecular Insights on ventricular cardiomyocyte maturation deficit. **(a)** Gene coefficient scatter plot comparing ventricular and atrial cardiomyocytes in cardioids relative to their fetal counterparts. **(b)** Enrichment analysis of 420 downregulated genes in cardioid ventricular cardiomyocytes. The dashed line indicates the significance threshold of false discovery rate (FDR) = 0.05. **(c)** Scatter plot comparing detection frequencies of fatty-acid metabolism genes between cardioid and fetal ventricular cardiomyocytes. **(d)** Paired density plots with Hedges’ g score comparing fetal (upper, grey) and cardioid (lower, orange) cardiomyocytes for electron transport, oxidative phosphorylation, cell cycle, fatty acid β-oxidation and fatty acid utilization. Vertical lines indicate group medians. **(e)** Cardioid-to-fetal gene detection ratios for four functional steps of fatty acid metabolism. The horizontal reference line indicates the equal level with fetal cardiomyocytes. **(f)** Sample-level gene detection ratios between fatty acid utilization and β-oxidation enzymes across fetal developmental ages in ventricular (blue) and atrial (amber) cardiomyocytes, with cardioid samples displayed separately on the right. **(g)** Comparison of the same ratio between ventricular and atrial cardiomyocytes in both fetal hearts and cardioids (two-sided Mann–Whitney test with ***P < 0.00 and n.s., not significant).

Further analysis of the fetal heart reference revealed a progressive increase in the detection of fatty-acid regulatory genes relative to β-oxidation enzymes between PCW 6 and 15 in both atrial-like and ventricular-like cardiomyocytes, whereas only P4 cardioid model fell within the fetal range (**Fig. 5f**). This ratio was higher in fetal ventricular than in fetal atrial cardiomyocytes, but no comparable chamber-specific difference was observed in cardioid cardiomyocytes (**Fig. 5g**). Compared with fetal cardiomyocytes, cardioid cardiomyocytes exhibited a higher relative representation of glycolytic genes, a lower representation of electron transport genes, and a comparable representation of β-oxidation genes (**Supplementary Fig. 7a–c**). We next examined P4 cardioids, which incorporated fatty-acid supplementation as part of a metabolic maturation strategy. Compared with the matched control condition, agonist treatment increased the expression of fatty-acid uptake-associated genes (*CD36* and *LPL*) but reduced the expression of genes involved in mitochondrial fatty-acid transport (*CPT1A*) and metabolic substrate regulation (*PDK4*) (**Supplementary Fig. 7d**). These contrasting responses suggest that increased expression of fatty-acid uptake-associated genes does not necessarily coincide with coordinated activation of mitochondrial fatty-acid transport and metabolic substrate regulation.

## DISCUSSION

Transcriptomic fidelity between organoids and their corresponding primary tissues has been commonly evaluated using two computational strategies: joint integration and reference projection. Joint integration combines organoid and primary tissue datasets into a shared transcriptional embedding, while batch correction may inadvertently remove genuine biological differences between organoid and primary cells. In contrast, reference projection maps organoid cells onto an independently established primary tissue atlas. However, direct similarity comparisons between projected organoid cells and the reference cells may introduce self-reference bias, because reference cells contribute to the expression profiles against which they are evaluated. Recent integrated single-cell atlases of neural and endoderm-derived organoids have advanced reference-based annotation and cross-model benchmarking^21,22^. Building upon these approaches, we developed a donor-held-out reference framework, in which human fetal heart datasets were divided into two donor groups, one for reference atlas construction and the other for fetal-cardioid transcriptomic comparison independently. Furthermore, we stratified the fetal heart reference into four developmental windows, enabling us to evaluate not only whether cardioid models generated the major cardiac cell populations but also the extent to which they recapitulated their developmental progression.

Herein, we constructed an integrated human fetal heart atlas spanning post-conception weeks (PCW) 5– 17 and resolved cardiovascular cell populations into stage-stratified developmental states. This reference atlas enabled standardized cell annotation and systematic comparisons of cellular composition, developmental identity, and transcriptomic fidelity across cardioid models. We also established an integrated human cardioid atlas by combining 13 cardioid models. Our cross-atlas benchmarking revealed that several cardioid models successfully recapitulated the specific developmental features claimed in their original publications, with neural cell coverage in P3 cardiac–neural crest assembloids^18^, blood and immune cell coverage in P6 blood-generating heart-forming organoids^17^, and higher endothelial population in P7 vascularized cardioids^12^. Meanwhile, our integrated analysis revealed substantial heterogeneity in cardiomyocyte chamber specification and maturation across cardioid models. Importantly, our framework distinguishes two complementary dimensions of developmental fidelity: the breadth of fetal developmental states covered by a cardioid model and the transcriptomic similarity of its cells to the corresponding fetal populations. Taking cardiomyocyte population as an example, 47 of 60 fetal states were represented, but mature ventricular states corresponding to PCW 15 remained absent across all cardioid models. Ventricular-like cardiomyocytes generally exhibited different sarcomeric and metabolic maturation trajectory than their atrial-like counterparts, suggesting that atrial and ventricular identities emerge early, whereas cardiomyocyte maturation continues through subsequent fetal and postnatal stages along region-specific developmental trajectories^4,33,34^.

During heart development, cardiomyocytes progressively increase their mitochondrial oxidative capacity, with fatty-acid oxidation becoming a major energy source after birth. To promote this metabolic switch in vitro, culture media are modified to favor fatty-acid utilization over glucose metabolism in 2D hiPSC-derived cardiomyocyte cultures^35–37^. In contrast, metabolic maturation strategies have been less explored in multicellular cardioid models. Our analysis revealed that the most pronounced transcriptional deficiencies in cardioid cardiomyocytes were concentrated in genes regulating fatty-acid uptake, mitochondrial transport, and metabolic substrate selection, rather than in downstream mitochondrial β-oxidation enzymes. Recent cardiomyocyte maturation approaches focusing on fatty-acid utilization, substrate availability, and activation of metabolic regulatory pathways may therefore warrant further investigation and validation in multicellular cardioid models^38,39^. Among the cardioid models, P4 incorporated metabolic conditioning with transient activation of AMPK and estrogen-related receptors to promote functional maturation. However, P4 exhibited limited coverage of fetal reference cell states, raising the question of whether cardiomyocyte-directed metabolic maturation strategies might influence the maintenance or differentiation of other cell populations within multicellular cardioids. Furthermore, it remains unclear how these interventions affect chamber-specific metabolic maturation, particularly given our findings that atrial and ventricular cardiomyocytes exhibit distinct patterns and trajectories of metabolic maturation. In addition, other maturation stimuli, including electrical pacing and mechanical loading, have been extensively investigated in engineered heart tissues, but were not systematically represented among the cardioid models yet.

Together, our study establishes a reference-anchored single-cell benchmarking framework that reveals both the collective developmental potential and persistent limitations of human cardioid models. The framework also supports assessments of cardiomyocyte maturation by assigning artificial PCW ages to in vitro cells, thereby unifying transcriptional resemblance to fetal developmental states and actual developmental timing. By identifying which developmental states and molecular programs are consistently underrepresented, this framework provides a foundation for rationally improving cardioid differentiation protocols and advancing the developmental fidelity of human in vitro heart models. Beyond the present comparison, the integrated atlas provides a reference resource for evaluating future cardioid models. New cardioid datasets can be annotated against a shared developmental reference, allowing their cellular identities, developmental state coverage, and transcriptomic similarity to be compared with existing cardioid models. Furthermore, the integrated atlas provides a multi-model reference for interpreting disease-associated or experimentally perturbed cell states and identifying transcriptional programs that remain insufficiently represented in current models.

## METHODS

### Human fetal heart reference atlas construction

#### Data Preprocessing

We constructed an integrated human fetal heart reference atlas using four published scRNA-seq datasets spanning PCW 5–17^3–6^ (**Supplementary Table 1**). Cells expressing fewer than 200 genes or containing fewer than 500 total counts were excluded. Additional outliers were identified using a five-median-absolute-deviation (MAD) threshold^40^, applied separately within each dataset to log-transformed total counts, detected gene numbers, and the fraction of counts from the 20 highest expressed genes. Potential doublets were identified using Scrublet^41^ in Scanpy (v1.11.4) for each sample with an expected doublet rate of 0.06. Mitochondrial-content filtering had been performed upstream of the deposited data object. Of 256,755 barcodes, 5.3% were removed at quality control. Cells with high hemoglobin expression were flagged but retained to preserve erythroid populations. Next, principal component analysis was performed on the retained cells. The resulting reference atlas comprised 243,109 cells across 67 samples from 35 donors.

#### Data integration and annotation

We systematically evaluated multiple unsupervised integration strategies, comprising an unintegrated baseline and seven configurations from five integration methods^23–27^, using dataset identity as the primary batch variable. Among these, scVI (scvi-tools v1.3.3) was configured with 30 latent dimensions, two neural network layers, and gene-batch-specific dispersion. An additional Harmony configuration used sample identity rather than dataset identity for batch correction. The original cell annotations from the four source publications were used as reference labels for evaluating biological conservation but were withheld during integration and subsequent manual annotation. Integration performance was assessed using scIB metrics (scib-metrics v0.6.0)^28^, which quantify the balance between batch correction and preservation of biological heterogeneity. Following integration, cells were clustered using the Leiden algorithm (leidenalg v0.12.0)^42^ on the selected embedding. Cell identities were manually assigned based on canonical marker genes. Cell cycle activity was assessed independently as a cellular state rather than treated as a distinct lineage.

#### Cardiomyocyte chamber identity, maturation, and pseudotime trajectory

Cardiomyocyte maturation was quantified using eight genes associated with sarcomeric organization and calcium handling genes (TTN, CASQ2, RYR2, MYBPC3, ACTN2, PLN, ATP2A2, and TNNI3). Chamber specification was evaluated per subcluster using classic ventricular (MYL2, MYL3, MYH7, IRX4, and HEY2) and atrial (NPPA, NR2F2, KCNJ3, SLN, MYL4, and KCNA5) gene set. After z-scoring across the subclusters, the absolute difference between ventricular and atrial scores represents the strength of chamber identity. Subclusters with an absolute score difference below 0.75 were classified as chamber-uncommitted, whereas the remaining subclusters were assigned to the dominant atrial or ventricular identities. Each group was then split into lower- or higher-maturation populations based on the group-specific median maturation score. To reconstruct their developmental progression, we generated a cardiomyocyte-specific nearest-neighbor graph and applied diffusion map analysis^31^. The trajectory was rooted at the least chamber-committed cardiomyocyte from the earliest developmental week with sufficient cell representation. The resulting diffusion coordinate was oriented to increase with developmental age and rank-transformed to generate a continuous pseudotime.

### Human cardioid atlas construction

#### Data Preprocessing

We constructed an integrated human cardioid atlas from 13 published scRNA-seq datasets^7–20^, comprising 455,173 cells across 58 samples (**Supplementary Table 2**). Sample-level metadata, including organoid type, pluripotent stem cell line, sequencing chemistry, scaffold conditions, assay modality, co-culture components, and differentiation day, were manually curated from the original publications. Sample identity was used as the batch covariate throughout subsequent analyses to account for technical variability. Original cell annotations from corresponding publications were retained as metadata but excluded from the integration and annotation procedures. Cells were filtered based on total transcript counts, detected gene numbers, mitochondrial transcript fractions, and median absolute deviation (MAD)-based outlier detection^40^. Potential doublets were identified using Scrublet as implemented in Scanpy (v1.11.4), SOLO in scVI-tools (v1.3.3), and scDblFinder^41,43,44^, applied separately to each cohort. Continuous doublet scores from the three methods were compared using rank correlations before applying binary classification thresholds. Ambient RNA was corrected on the filtered count matrices with decontX^45^.

#### Reference similarity spectrum and hierarchical cell type annotation

Reference human fetal heart cells were stratified into four developmental windows, PCW 5–7, 8–10, 11–13, and 14–17, and clustered within each window. The resulting clusters were combined to define 199 stage-stratified reference cell states. We then applied the reference similarity spectrum (RSS) approach^32^ to quantify transcriptional relationships between individual cardioid cells and human fetal heart reference states. For each cardioid cell, Spearman rank correlations were calculated between its gene expression profile and the mean expression profiles of all 199 reference states, which generated a 199-dimensional similarity vector for each cardioid cell. Rather than assigning each cardioid cell exclusively to its highest-scoring reference state, we retained the complete similarity spectrum to preserve information about its relationships with multiple developmental states. Cardioid cells were initially clustered in the 199-dimensional reference similarity space and annotated with Snapseed^21^, a hierarchical marker-based classification framework, before transcriptomic integration. Through manual marker curation, seven major populations were identified: cardiomyocytes (TNNT2, ACTC1, NKX2-5), epicardial–stromal cells (COL3A1, COL1A1, DCN), early embryonic cells (POU5F1, NANOG, LIN28A), endodermal cells (EPCAM, FOXA2), endothelial cells (PECAM1, CDH5, KDR), blood and immune cells (PTPRC, LAPTM5, CORO1A), and mural cells (PDGFRB, TAGLN, ACTA2).

#### Cardioid atlas integration

Integration was performed using 4,000 highly variable genes selected from the shared gene space with batch-aware feature selection. Sample identity, rather than study identity, was used as the batch covariate to account for technical differences among samples from the same publication. The five embedding configurations included unintegrated principal components, Harmony (harmonypy v2.0.2; 50 principal components), scVI, scANVI (scvi-tools v1.3.3), and scPoli (scArches v0.6.1)^23,26,46^. Harmony and scVI were applied as unsupervised integration approaches, whereas scANVI and scPoli incorporated the preliminary marker-based cell annotations as supervisory information. Integration performance was evaluated using scIB metrics (scib-metrics v0.6.0)^28^. The preliminary lineage annotations derived from the reference similarity spectrum and marker-based classification served as biological labels for evaluating integration performance. Based on batch correction and biological conservation, we selected the unsupervised scVI framework to construct the final integrated cardioid atlas. This approach also maintained methodological consistency with human fetal heart reference.

### Cardioid cardiomyocyte subtype classification

#### Chamber-specific marker discovery using anatomically dissected fetal heart tissues

To establish a robust marker panel for chamber identity, we systematically evaluated 23 candidate chamber-specific genes, using human fetal heart reference dataset containing anatomically dissected atrial and ventricular samples. Anatomical chamber identities were retrieved from the original sample metadata, including nine donors with both chambers represented. Each candidate marker was independently evaluated for its ability to distinguish atrial from ventricular cardiomyocytes within individual donors. Chamber discrimination for each donor was quantified as the area under the receiver operating characteristic curve (AUC) against the dissected chamber. The resulting values were then averaged across donors. The final chamber identity panel comprised six genes: FHL2, LBH, and IRX3 for ventricular identity, and NR2F2, NR2F1, and KCNA5 for atrial identity. These genes gave the largest donor-averaged discrimination of the candidates tested, and each marked the same chamber in every donor. These six markers were used to calculate continuous chamber identity scores for cardiomyocytes in fetal reference or cardioid models.

#### Chamber identity scoring for cardioid cardiomyocytes

For each cardioid cardiomyocyte, the score *Si* is the difference between the mean standardized expression of ventricular and atrial marker genes:

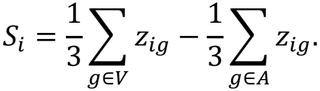

Each gene is standardized across the entire set of cardioid cardiomyocytes:

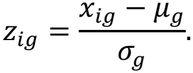

Here, *V* contains the ventricular markers FHL2, LBH, and IRX3, whereas *A* contains the atrial markers NR2F2, NR2F1, and KCNA5. The variable *x_i_*_g_ denotes the expression of gene *g* in cell *i*; *μ*_g_ and *σ*_g_ denote its mean and standard deviation across all 192,328 cardioid cardiomyocytes.

Based on this score, cardiomyocytes were classified into four categories: ventricular-like (vCM-like; score *Si* ≥ +0.5), atrial-like (aCM-like; score *Si* ≤ −0.5), intermediate (−0.5 < score *Si* < +0.5), and uncommitted (less than two of the six markers detected). The chamber identity threshold was calibrated against a second per-cell classification with a different normalization method. This classification used the same six chamber markers but normalized against original count matrices for each cell, instead of the selected genes used for atlas integration. Agreement is calculated separately within each of the 13 cardioid datasets and pooled using the number of cardiomyocytes contributing to each comparison:

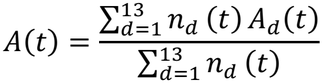

Here, *t* is the absolute chamber identity score threshold, *A_d_*(*t*) is the agreement between the two-chamber identification within dataset *d*, and *n_d_*(*t*) is the number of cardiomyocytes included in that dataset’s agreement calculation at threshold *t*. The smallest threshold was prespecified to achieve 90% agreement between these two classification methods

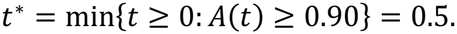

At the selected threshold of ±0.5, agreement was:

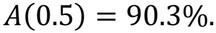

To further determine whether atrial and ventricular transcriptional programs were distinctly segregated within individual cardiomyocytes, we examined the co-detection of chamber-specific markers in both atlases. A cardiomyocyte was considered positive for a chamber-specific program when at least two of its three marker genes were detected. The probability of detecting the atrial program in ventricular-negative cells was 3.3- to 14.4-fold higher than in ventricular-positive cells in the fetal heart reference, compared with only 2.1- to 2.8-fold higher in cardioid cardiomyocytes.

### Troponin I isoform switching

To assess cardiomyocyte maturation, we quantified the troponin I isoform switch by summing the raw counts of *TNNI1* and *TNNI3* across cardiomyocytes within each group and calculating the ratio *TNNI3*/(*TNNI1* + *TNNI3*). Groups were defined by different PCW stages in the fetal heart reference and by different models in the cardioid atlas. The resulting ratio was normalized to the mean value of 0.995 obtained from 14 adult ventricular donors in the Heart Cell Atlas^47^ and expressed as a percentage of the adult reference. Two cardioid models were presented separately from the cross-model comparison: P8, which contained only 609 cardiomyocytes, and P4, the only single-nucleus RNA-seq dataset^48,49^. P4 was compared with its matched control condition from the same study and sequencing chemistry. Differences between ventricular-like and atrial-like cardiomyocytes within each cardioid model were assessed using paired Wilcoxon signed-rank tests.

### Construction of a cross-atlas shared transcriptomic space

#### Donor-held-out reference construction and distance calibration

To enable unbiased comparisons between cardioid and fetal heart cells, we constructed a reference similarity space in which both atlases were evaluated independently. We partitioned the human fetal heart reference at the donor level into a reference-building group and a held-out evaluation group. The partition was selected to include all four source datasets in both groups while maximizing the number of stage-stratified reference states containing at least 50 cells for profile construction. Of the 199 reference states, 193 met this criterion. Reference expression profiles were calculated exclusively from the reference-building group. Cells from the held-out fetal heart group and the cardioid atlas were then independently projected onto the resulting 193-dimensional reference similarity space. Each cell’s similarity vector was standardized across the 193 reference states before embedding and distance calculations^50^. To establish an appropriate baseline for evaluating the transcriptomic distance between cardioid and fetal cardiomyocytes, we used the donor-excluded baseline for distance-based evaluations, in which query cells and their nearest reference neighbors are not from the same donor.

#### Projection onto the fetal heart reference and cardioid-to-fetal distance estimation

To visualize cardioid cells relative to human fetal heart development, we projected cardioid cells onto the existing fetal heart reference UMAP using nearest-neighbor mapping in the shared 193-dimensional reference similarity space. For each cardioid cell, we identified its 15 nearest fetal reference neighbors and assigned its projected UMAP coordinates as the median position of these neighbors, without re-embedding or jointly integrating the two atlases. We also calculated the mean distance to these neighbors to quantify the transcriptomic similarity of cardioid cells to developmental states represented in the fetal heart reference. We used the donor excluded baseline to establish an appropriate baseline for interpreting these distances. The 99th percentile of this distribution was used as the distance threshold. Cardioid cells exceeding this threshold were considered more distant from the fetal reference than 99% of fetal cells evaluated against reference cells from independent donors.

#### Depth-stratified comparisons between the two atlases

To account for differences in sequencing depth and gene detection efficiency between the fetal heart and cardioid atlases, cross-atlas comparisons were performed within strata of observed cellular detection depth. For example, cardioid cardiomyocytes exhibited higher median sequencing depth than fetal reference cardiomyocytes, with 4,134 versus 2,176 detected genes and 10,117 versus 7,148 total counts per cell, respectively. For transcriptomic similarity analyses, cells were stratified by the number of detected genes per cell, using seven strata spanning 500–5,000 detected genes. For gene detection-based analyses, cells were stratified by total transcript counts using six intervals: 0–2,999, 3,000–4,999, 5,000–7,999, 8,000– 11,999, 12,000–19,999, and ≥20,000 counts. Cross-atlas differences were evaluated within the corresponding depth strata, and pooled estimates were reported together with the number of strata showing consistent differences.

#### Quantification of developmental cell-state presence and coverage

To systematically evaluate how well different cardioid models recapitulated the cellular diversity of the human fetal heart, we quantified their representation across fetal reference cell states using complementary presence and coverage metrics^21,22^. Presence was defined as the proportion of cells from that cardioid model assigned to the state divided by the corresponding proportion of held-out fetal reference cells. A presence value of 1 indicated that the state was represented at the same relative frequency as in the fetal reference. A reference cell state was considered reached by a cardioid model when its presence score is higher than 0.5. A state was considered covered across all cardioid models when at least one cardioid model reached this threshold. Overall coverage is calculated by pooling cells across all cardioid datasets to quantify their collective representation of fetal developmental states. The maximum presence achieved by any individual model for each state is also calculated, enabling identification of developmental states captured by specific differentiation strategies that might otherwise be underrepresented in the pooled atlas.

### Fatty-acid metabolism analysis

Genes involved in fatty-acid metabolism were categorized into four modules (**Supplementary Table 3**): fatty-acid utilization (8 genes), β-oxidation enzymes (45 genes), lipid sensors (9 genes), and negative regulators of fatty-acid metabolism (3 genes). To compare the expression of these modules between cardioid and fetal ventricular cardiomyocytes, we calculated the detection rate of each gene, defined as the proportion of cells expressing the gene. For each gene, the detection-rate ratio was calculated by dividing its detection rate in cardioid ventricular-like cardiomyocytes by that in fetal ventricular cardiomyocytes. Genes detected in fewer than 10% of fetal ventricular cardiomyocytes were excluded. The distributions of detection-rate ratios were compared between functional modules using two-sided Wilcoxon rank-sum tests.

To identify transcriptional differences between cardioid and fetal cardiomyocytes, we performed differential gene expression analysis based on sample-level pseudobulk profiles. Gene counts were summed across cardiomyocytes within each sample, which were subsequently averaged to obtain one representative expression profile per cardioid model or fetal reference dataset. Twelve cardioid models were compared with four fetal heart reference datasets using two-sided Mann–Whitney U tests, followed by Benjamini–Hochberg correction for multiple testing. Differentially expressed genes were identified using three criteria: (1) an absolute mean expression difference greater than 1 on the log2 scale; (2) consistent direction of expression change in at least 75% of cardioid models relative to the fetal reference mean; and (3) a false discovery rate below 0.05.

### Reproducibility

All 13 published cardioid datasets meeting the inclusion criteria and all four human fetal heart reference datasets were included in this study. Exclusions specific to individual analyses are described in the corresponding Methods sections. Sample sizes were determined by the availability of published data. Randomization and blinding were not applicable because all analyses were computational and performed using previously published datasets. The statistical units, biological replicates, sample sizes, and statistical tests are specified in the relevant Methods sections and figure legends. To ensure computational reproducibility, fixed random seeds were applied to all stochastic procedures, including nearest-neighbor graph construction, Leiden clustering, UMAP embedding, variational model training, doublet detection, gene module scoring, bootstrapping, and permutation testing. All random seeds and computational parameters are documented in the deposited code. Analyses were performed using Python v3.12.13 and R v4.5.3.

## Data availability

The integrated human cardioid atlas, fetal heart reference-state expression profiles, 193-dimensional reference similarity representations, and reference-state presence scores are publicly available through Zenodo. The published datasets for fetal heart reference are available at GEO under GSE106118^4^, at the European Genome-phenome Archive under EGAS00001003996^3^ and EGAS50000001029^6^, and from the UCSC Cell Browser^5^. Researchers with authorized access to the original datasets can reconstruct the fetal heart reference atlas using the deposited code and the corresponding source data.

## Acknowledgement

This work was supported by the NIH NICHD [R01HD101130, R21HD114581, R15HD108720]. Work in the Aguirre lab was supported by the NIH (K01HL135464 and R01HL151505), Corewell Health, ARDF, and the Saving Tiny Hearts Foundation.

## Author Contributions

Y.L. and Z.M. designed the study. Y.L. performed the computational analysis. H.Y. and Z.M. oversaw the cardioid model integration. X.W. provided biological insights on cardiomyocyte maturation and molecular analysis. Y.L. and Z.M. wrote the manuscript with input from all authors. Z.M. supervised project development and funded the study.

## SUPPLEMENTARY MATERIALS

**Supplementary Figure 1.**
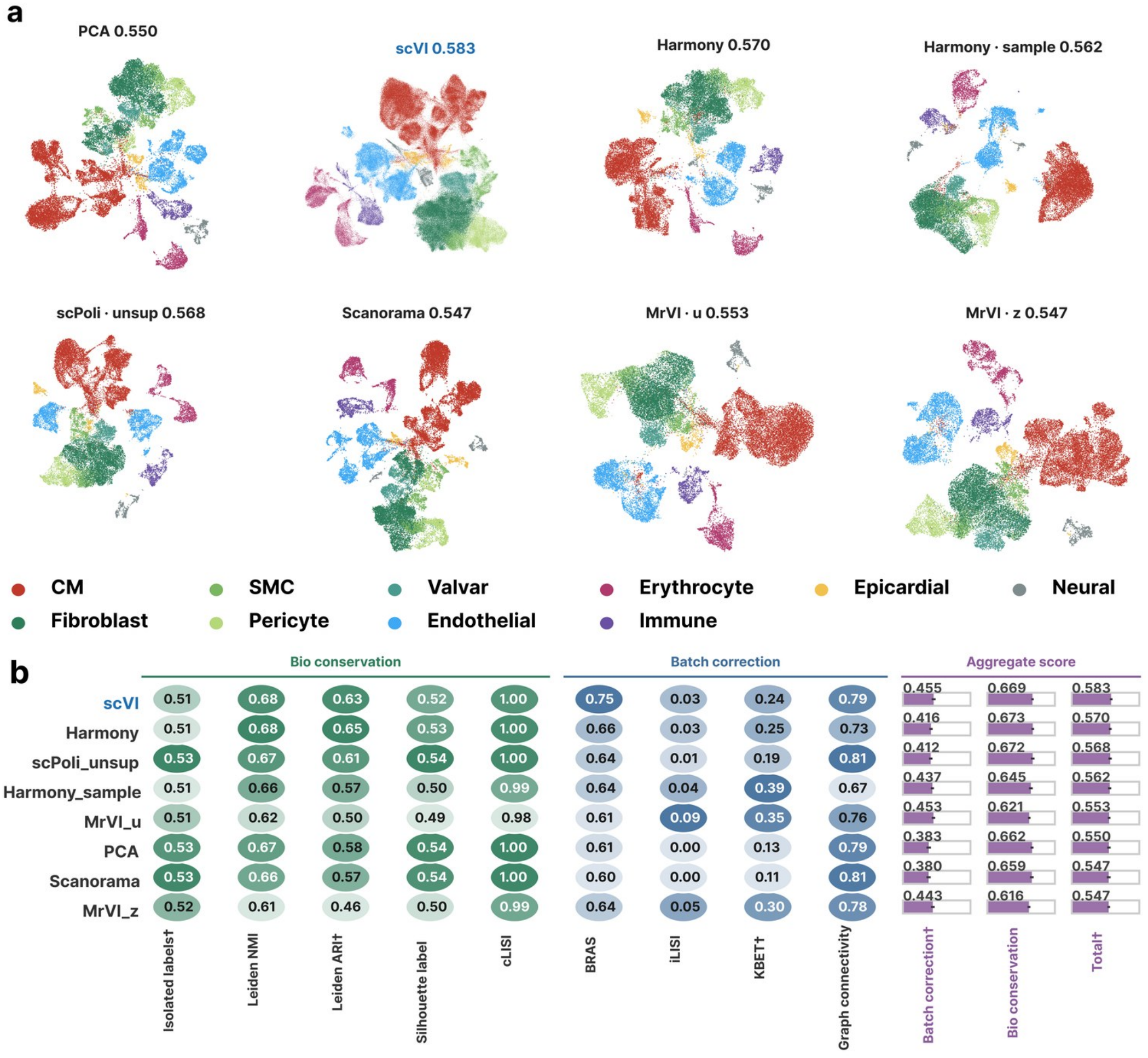
Benchmarking of data integration methods for constructing the human fetal heart reference atlas. **(a)** UMAP embeddings generated from unintegrated PCA representations and seven alternative integration configurations with cell-type annotations. **(b)** Quantitative comparison of the eight embeddings using scIB metrics evaluating biological conservation and batch correction. Methods are ranked by their aggregate scores, with scVI achieving the highest overall score (0.583).

**Supplementary Figure 2.**
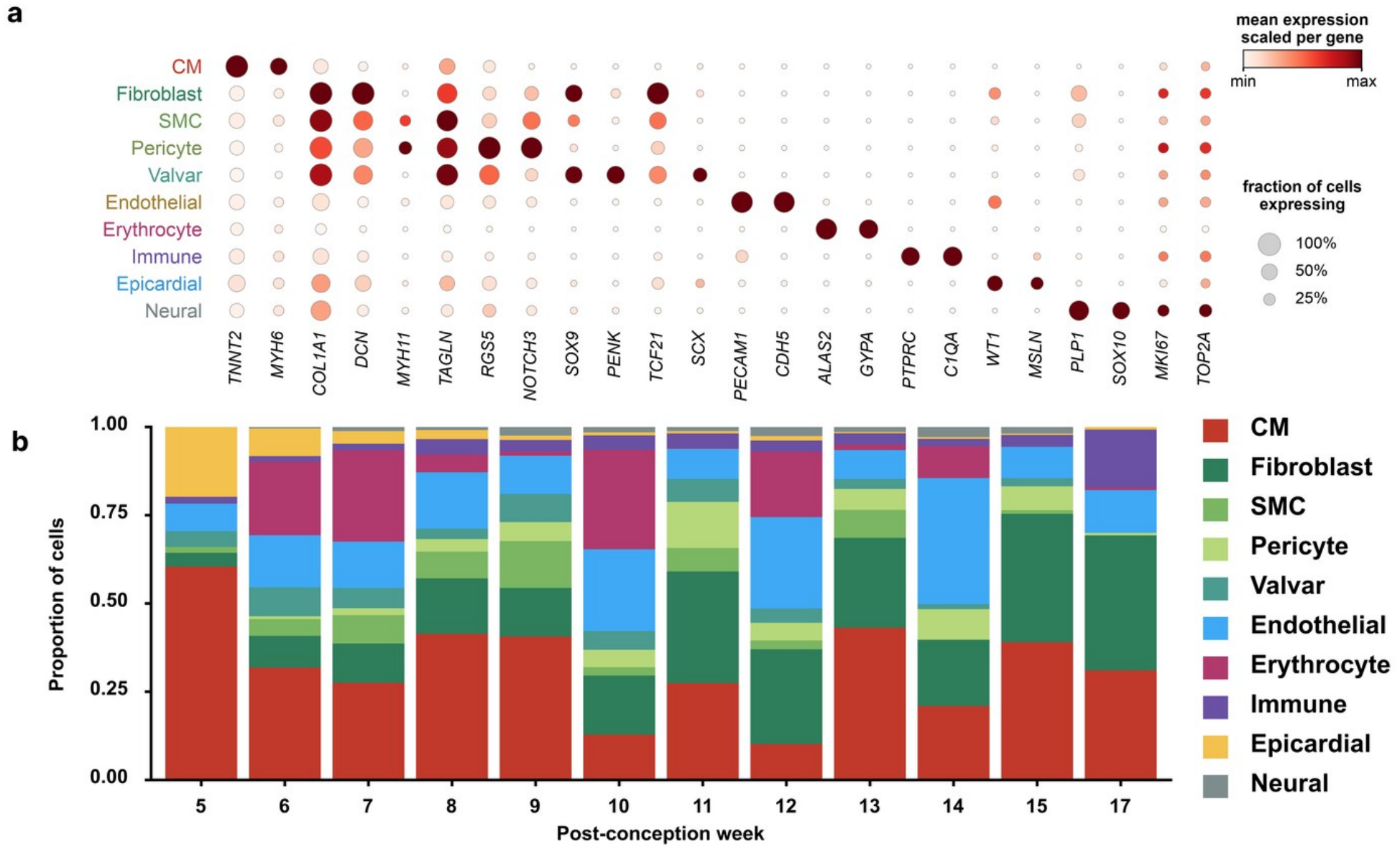
Developmental composition of the human heart reference atlas. **(a)** Dot plot showing the expression of canonical lineage markers across the ten annotated cell types. **(b)** Cell-type composition across the 12 post-conception weeks (PCW). CM, cardiomyocyte; SMC, smooth muscle cell.

**Supplementary Figure 3.**
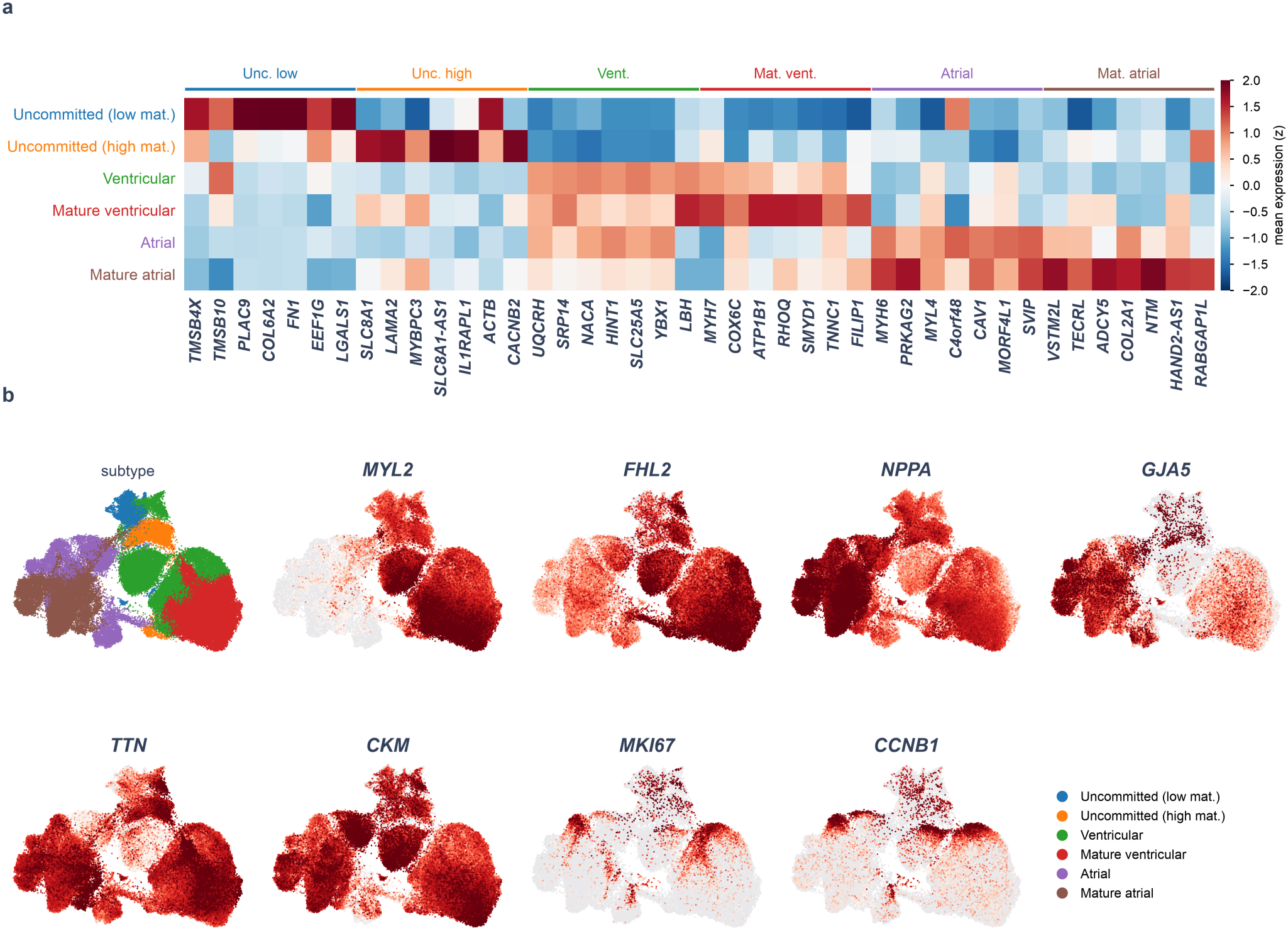
Transcriptional characterization of the six cardiomyocyte subtypes in the fetal heart reference atlas. (a) Expression of the top seven marker genes for each cardiomyocyte subtypes. **(b)** UMAP embeddings of the cardiomyocyte population colored by subtype annotation and gene expression for chamber identity (*MYL2*, *FHL2*, *NPPA* and *GJA5*), maturation (*TTN* and *CKM*) and proliferation (*MKI67* and *CCNB1*).

**Supplementary Figure 4.**
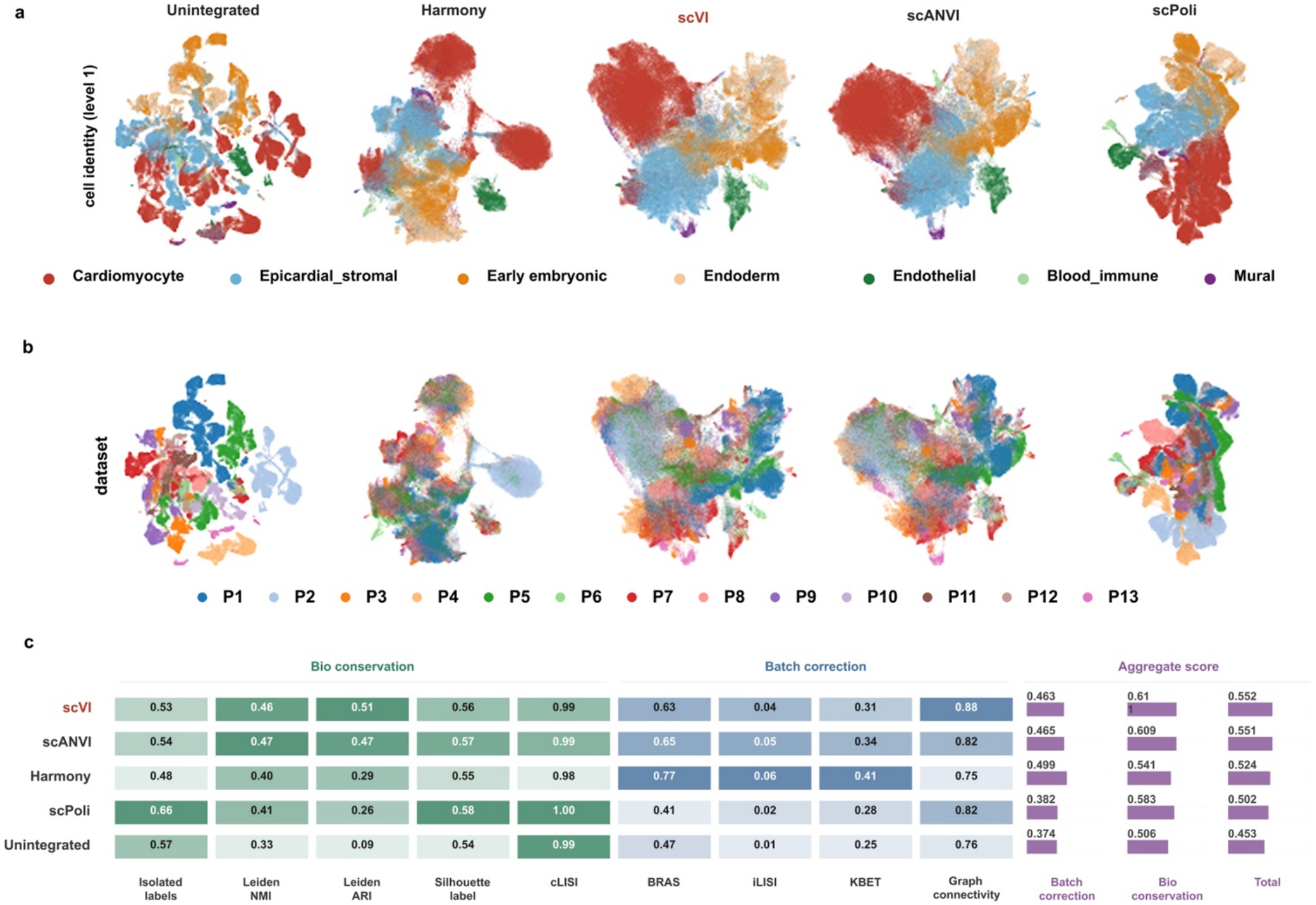
Benchmarking of data integration methods for constructing the cardioid atlas. UMAP embeddings of the unintegrated cardioid dataset with **(a)** four integration methods (Harmony, scVI, scANVI and scPoli) and **(b)** 13 cardioid models. **(c)** Quantitative comparison of integration performance using scIB metrics for biological conservation and batch correction. scVI achieved the highest aggregate score and was selected for construction of the integrated cardioid atlas.

**Supplementary Figure 5.**
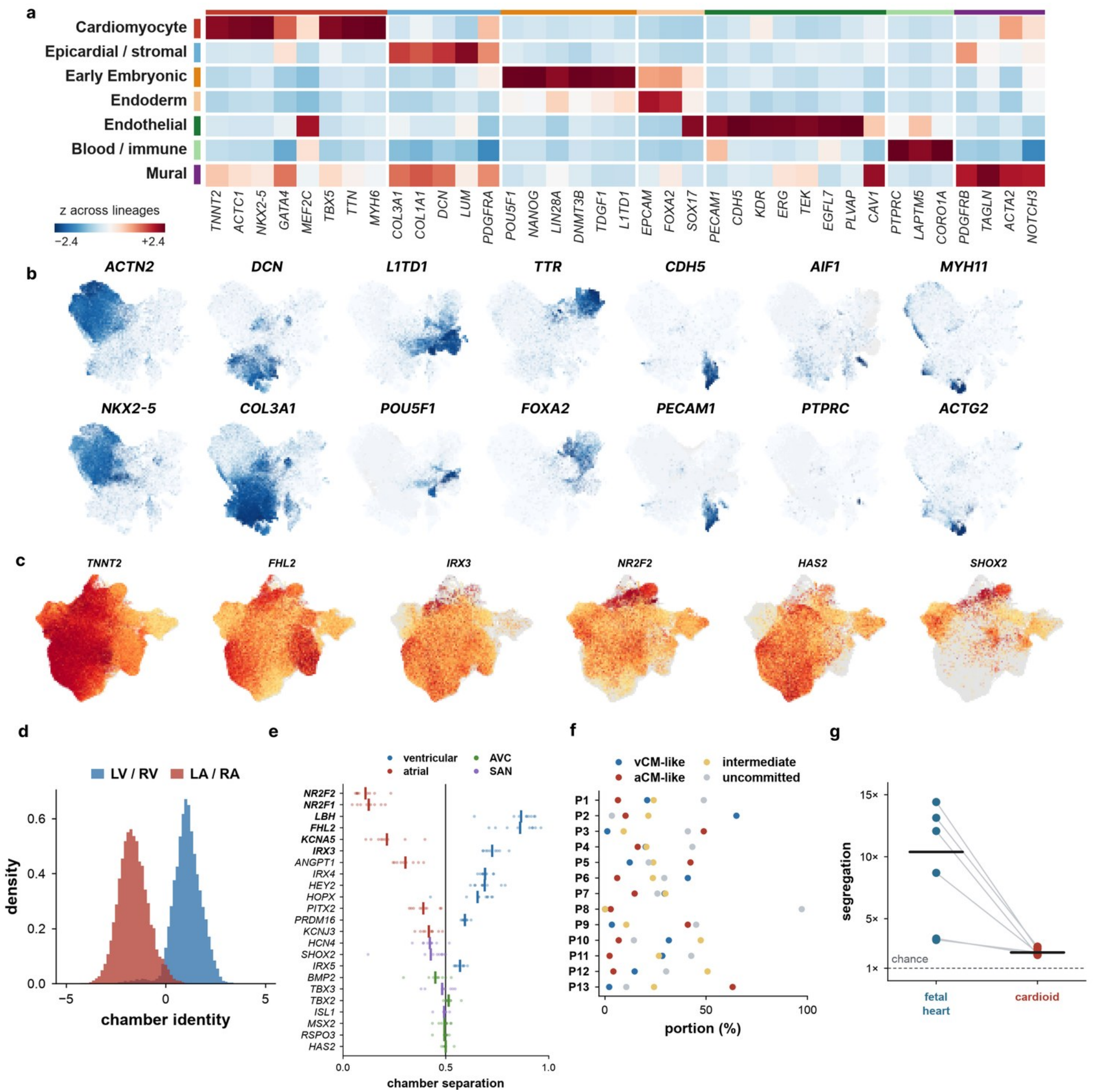
Cell-lineage annotation and cardiomyocyte chamber classification in the cardioid atlas. **(a)** Gene expression of lineage markers across the seven cardioid lineages. **(b)** UMAP embeddings of the integrated cardioid atlas with expression of lineage gene markers. **(c)** UMAP embeddings of the cardiomyocyte population with expression of six representative markers associated with ventricular, atrial, atrioventricular canal (AVC) and sinoatrial node (SAN) identities. **(d)** Distributions of per-cell chamber identity scores in fetal cardiomyocytes isolated from anatomically defined ventricular (LV/RV) and atrial (LA/RA) chambers. **(e)** Chamber separation scores of individual marker genes. **(f)** Relative proportions of the four cardiomyocyte chamber classes across the thirteen cardioid models. **(g)** Comparison of chamber identity between fetal and cardioid cardiomyocytes. vCM, ventricular cardiomyocyte; aCM, atrial cardiomyocyte; AVC, atrioventricular canal; LA, left atrium; LV, left ventricle; RA, right atrium; RV, right ventricle; SAN, sinoatrial node.

**Supplementary Figure 6.**
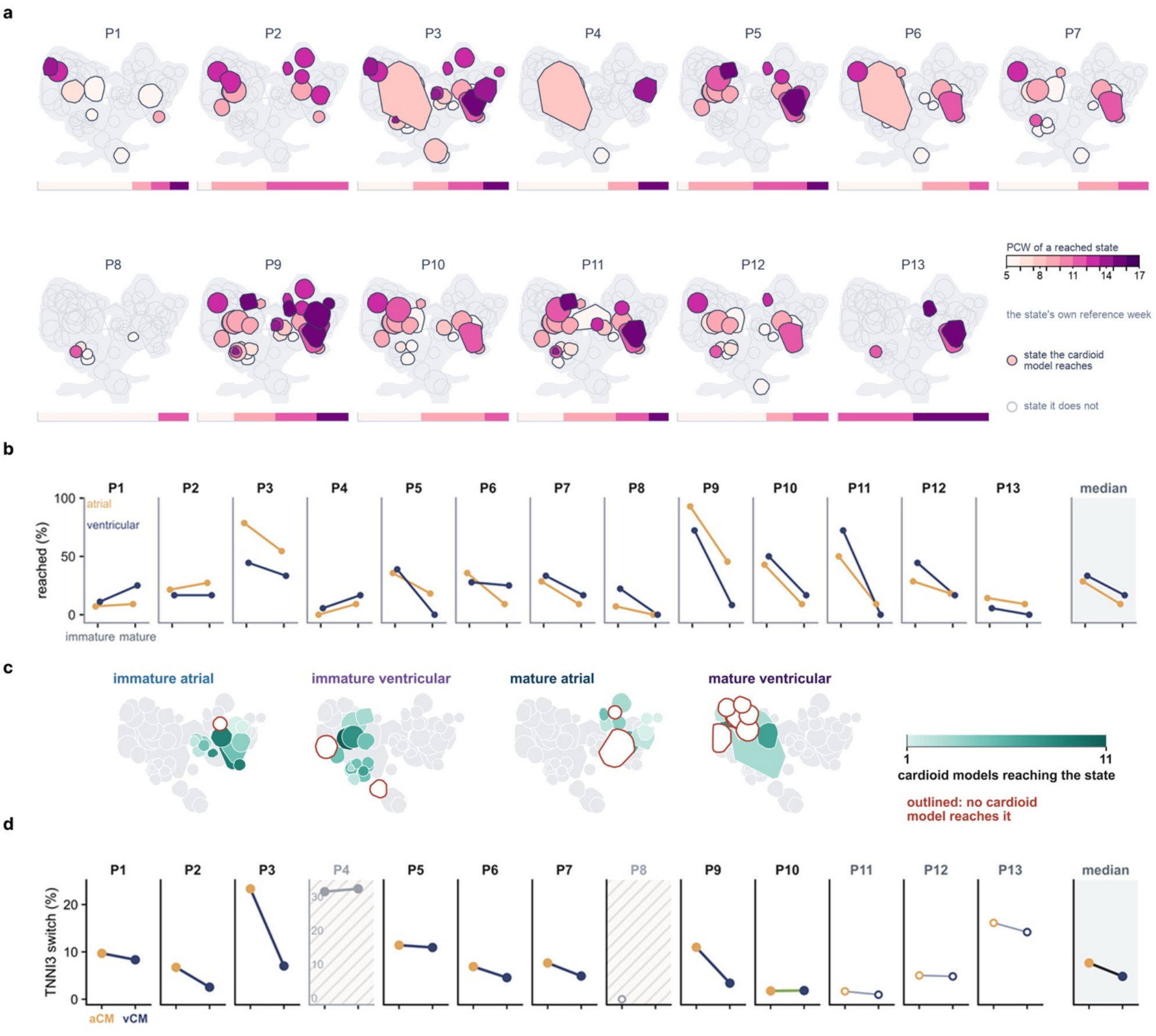
Cardiomyocyte reference states reached by individual cardioid models. **(a)** The reference cardiomyocyte states with defined developmental PCW reached by individual cardioid models. **(b)** Paired plot comparing the percentage of immature versus mature cardiomyocyte states reached by each cardioid model. **(c)** The reference cardiomyocyte states with four subtypes reached by cardioid models. **(d)** Paired plot of the troponin I isoform switch comparing atrial-like (aCM-like) and ventricular-like (vCM-like) cardiomyocytes for each cardioid model.

**Supplementary Figure 7.**
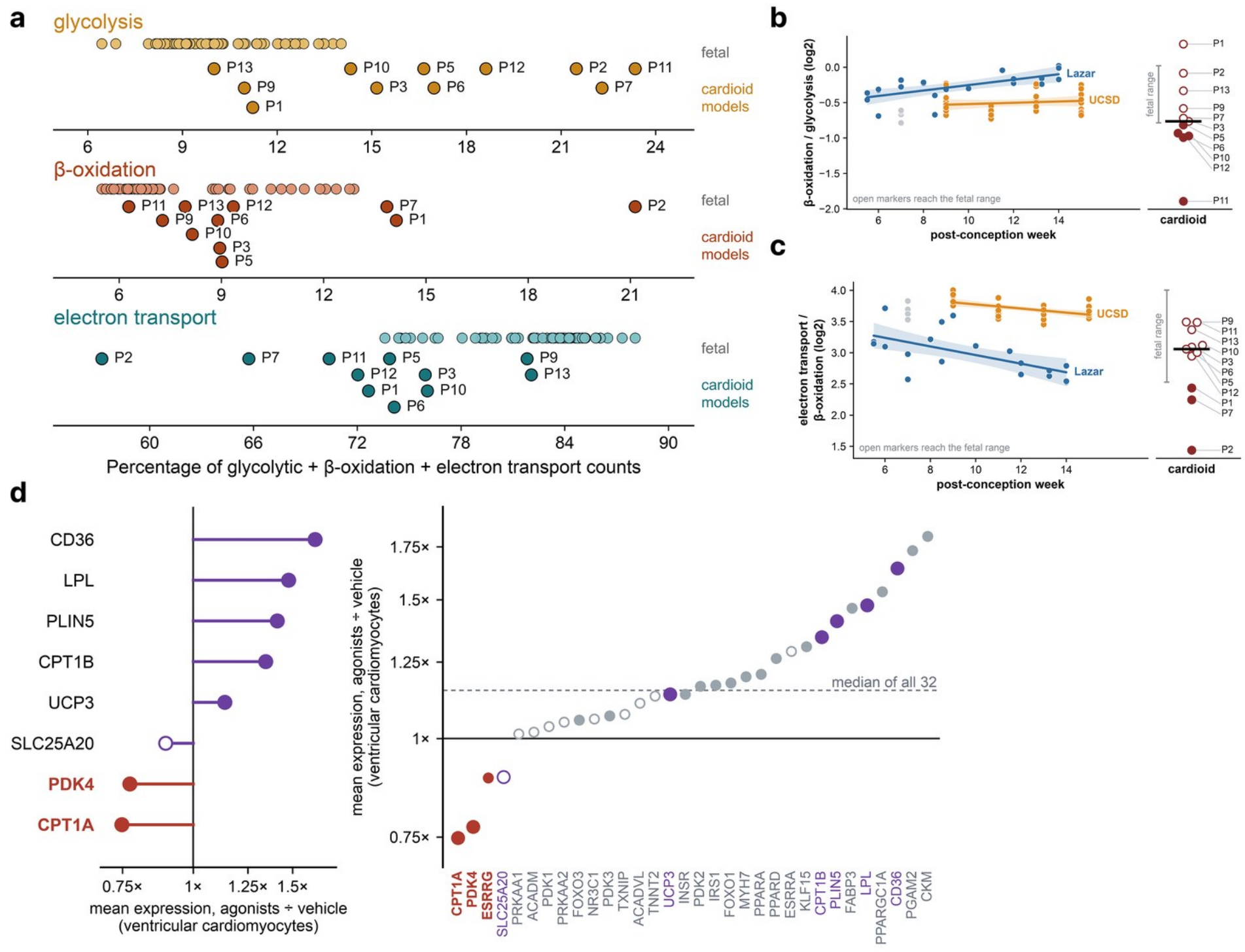
Metabolic maturation in cardioid cardiomyocytes. **(a)** The relative contributions of glycolysis, fatty acid β-oxidation and mitochondrial electron transport to the metabolism of cardiomyocytes from fetal heart reference (upper) and cardioid models (lower). The ratios of **(b)** β-oxidation to glycolysis and **(c)** mitochondrial electron transport to β-oxidation in fetal cardiomyocytes across post-conception weeks, with cardioid models displayed on the right. **(d)** Mean gene expression in P4 cardioid ventricular-like cardiomyocytes cultured in maturation-enhancing medium relative to matched vehicle controls. **(e)** Eight genes associated with fatty acid utilization were highlighted across all 32 fatty acid metabolism genes, showing downregulation of CPT1A, PDK4 and ESRRG in maturation-enhanced ventricular cardiomyocytes in P4 cardioids.

**Supplementary Table 1.** Human fetal heart reference datasets.

| **Donor** | **Dataset** | **PCW** | **Samples** | **Cells** |
|---|---|---|---|---|
| **Exp_1** | Asp | 7 | 1 | 1,775 |
| **Exp_2** | Asp | 7 | 1 | 1,691 |
| **1@5W** | Cui | 5 | 4 | 359 |
| **1@6W** | Cui | 6 | 4 | 160 |
| **2@6W** | Cui | 6 | 4 | 186 |
| **1@7W** | Cui | 7 | 4 | 166 |
| **2@7W** | Cui | 7 | 4 | 291 |
| **3@7W** | Cui | 7 | 4 | 143 |
| **1@9W** | Cui | 9 | 4 | 165 |
| **1@10W** | Cui | 10 | 4 | 165 |
| **1@13W** | Cui | 13 | 4 | 163 |
| **2@13W** | Cui | 13 | 4 | 147 |
| **1@15W** | Cui | 15 | 4 | 103 |
| **1@17W** | Cui | 17 | 4 | 153 |
| **2@17W** | Cui | 17 | 4 | 127 |
| **XDD:400** | Lazar | 5.5 | 2 | 4,459 |
| **XDD:395** | Lazar | 6 | 2 | 12,483 |
| **XDD:5743:326** | Lazar | 6 | 1 | 5,141 |
| **XDD:399** | Lazar | 7 | 2 | 9,708 |
| **XDD:1003:334** | Lazar | 8 | 2 | 21,947 |
| **XDD:0600:318** | Lazar | 8.5 | 1 | 3,402 |
| **XDD:2924:342** | Lazar | 8.5 | 1 | 5,813 |
| **XHU:3565:310** | Lazar | 9 | 1 | 5,249 |
| **XDD:394** | Lazar | 10 | 1 | 3,339 |
| **XDD:390** | Lazar | 11.5 | 1 | 2,240 |
| **unknown** | Lazar | 12 | 2 | 5,653 |
| **XDD:380** | Lazar | 13.25 | 2 | 5,338 |
| **XDD:385** | Lazar | 14 | 3 | 12,721 |
| **09W0D** | UCSD | 9 | 5 | 15,715 |
| **09W6D** | UCSD | 9.9 | 5 | 14,738 |
| **11W1D** | UCSD | 11.1 | 5 | 16,885 |
| **11W4D** | UCSD | 11.6 | 5 | 18,702 |
| **13W3D** | UCSD | 13.4 | 10 | 41,939 |
| **15W0D** | UCSD | 15 | 5 | 17,117 |
| **15W2D** | UCSD | 15.3 | 5 | 14,726 |

**Supplementary Table 2.** Human cardioid datasets.

|  | **System** | **Source** | **Accession** | **Cells** | **Samples** | **Culture day** |
|---|---|---|---|---|---|---|
| **P1** | Micropatterned cardioids | Hoang et al. 2026<sup>13</sup> | GSE293554 | 98,241 | 11 | 0–21 |
| **P2** | Multi-chamber cardioid | Schmidt et al. 2023<sup>20</sup> | GSE239890 | 82,201 | 9 | 7–9 |
| **P3** | Cardioid - neural crest assembloid | unpublished (Aguirre Lab)<sup>18</sup> | GSE280777 | 43,250 | 4 | 29–43 |
| **P4** | Maturation-enhanced cardiac organoid | Pocock et al. 2025<sup>9</sup> | GSE287136 | 41,669 | 4 | 30 |
| **P5** | Epicardioid | Meier et al. 2023<sup>10</sup> | GSE196516 | 38,537 | 8 | 2–30 |
| **P6** | Blood-generating heart-forming organoid | Dardano et al. 2024<sup>17</sup> | GSE239748 | 36,180 | 1 | 14 |
| **P7** | Gastruloid-derived cardiovascular organoid | Abilez et al. 2025<sup>12</sup> | GSE185194 | 25,602 | 5 | 16 |
| **P8** | Epicardial organoid | Wang et al. 2025<sup>11</sup> | GSE317739 | 24,340 | 3 | 7–18 |
| **P9** | Patterned primitive heart organoid | Volmert et al. 2023<sup>15</sup> | GSE218582 | 19,583 | 4 | 34 |
| **P10** | Atrioventricular-canal tissue | Ye et al. 2024<sup>19</sup> | GSE238107 | 15,303 | 3 | 11–15 |
| **P11** | Chambered cardioids | Ho et al. 2022<sup>51</sup> | GSE168464 | 15,106 | 3 | 8–21 |
| **P12** | Heart-forming cardioids with foregut | Drakhlis et al. 2021<sup>14</sup> | GSE150202 | 11,693 | 2 | 13 |
| **P13** | Cardiac and gut co-emergence organoid | Silva et al. 2021<sup>16</sup> | GSE153075 | 3,468 | 1 | 100 |

**Supplementary Table 3.** Fatty-acid gene sets.

| **Gene** | **Group** | **Cardioid vCM Detecting (%)** | **Fetal vCM Detecting (%)** | **Cardioid / Fetal Ratio** | **Detected in ≥10% of fetal vCMs** |
|---|---|---|---|---|---|
| **CD36** | Fatty-acid handling | 2.35 | 17.14 | 0.137 | yes |
| **CPT1A** | Fatty-acid handling | 7.06 | 13.97 | 0.505 | yes |
| **CPT1B** | Fatty-acid handling | 8.31 | 29.37 | 0.283 | yes |
| **LPL** | Fatty-acid handling | 1.06 | 35.75 | 0.030 | yes |
| **PDK4** | Fatty-acid handling | 0.41 | 13.16 | 0.031 | yes |
| **PLIN5** | Fatty-acid handling | 3.00 | 8.95 | 0.335 | no |
| **SLC25A20** | Fatty-acid handling | 11.81 | 6.56 | 1.800 | no |
| **UCP3** | Fatty-acid handling | 1.11 | 0.25 | 4.472 | no |
| **ABCD2** | Beta-oxidation enzymes | 0.36 | 0.02 | 22.859 | no |
| **ABCD3** | Beta-oxidation enzymes | 30.11 | 15.56 | 1.935 | yes |
| **ABCD4** | Beta-oxidation enzymes | 22.76 | 15.50 | 1.468 | yes |
| **ACAA1** | Beta-oxidation enzymes | 37.40 | 22.94 | 1.630 | yes |
| **ACAA2** | Beta-oxidation enzymes | 45.16 | 36.45 | 1.239 | yes |
| **ACAD10** | Beta-oxidation enzymes | 14.83 | 6.40 | 2.319 | no |
| **ACAD11** | Beta-oxidation enzymes | 18.50 | 1.76 | 10.487 | no |
| **ACADL** | Beta-oxidation enzymes | 1.83 | 3.12 | 0.587 | no |
| **ACADM** | Beta-oxidation enzymes | 52.15 | 41.83 | 1.247 | yes |
| **ACADS** | Beta-oxidation enzymes | 12.65 | 18.28 | 0.692 | yes |
| **ACADVL** | Beta-oxidation enzymes | 51.16 | 44.66 | 1.145 | yes |
| **ACAT1** | Beta-oxidation enzymes | 38.76 | 59.23 | 0.654 | yes |
| **ACAT2** | Beta-oxidation enzymes | 14.77 | 7.84 | 1.883 | no |
| **ACOT8** | Beta-oxidation enzymes | 12.36 | 8.93 | 1.385 | no |
| **ACOX1** | Beta-oxidation enzymes | 23.95 | 8.62 | 2.777 | no |
| **ACOX2** | Beta-oxidation enzymes | 7.58 | 3.20 | 2.371 | no |
| **ACOX3** | Beta-oxidation enzymes | 18.49 | 5.00 | 3.700 | no |
| **ACOXL** | Beta-oxidation enzymes | 3.90 | 0.61 | 6.413 | no |
| **AMACR** | Beta-oxidation enzymes | 12.27 | 1.40 | 8.766 | no |
| **AUH** | Beta-oxidation enzymes | 29.36 | 13.55 | 2.167 | yes |
| **BDH2** | Beta-oxidation enzymes | 32.37 | 17.31 | 1.870 | yes |
| **CPT2** | Beta-oxidation enzymes | 20.51 | 7.27 | 2.823 | no |
| **CRAT** | Beta-oxidation enzymes | 14.52 | 15.07 | 0.963 | yes |
| **CROT** | Beta-oxidation enzymes | 5.75 | 2.57 | 2.236 | no |
| **DECR1** | Beta-oxidation enzymes | 53.42 | 69.00 | 0.774 | yes |
| **ECHDC1** | Beta-oxidation enzymes | 28.53 | 16.42 | 1.738 | yes |
| **ECHDC2** | Beta-oxidation enzymes | 17.87 | 33.60 | 0.532 | yes |
| **ECHS1** | Beta-oxidation enzymes | 57.82 | 53.32 | 1.085 | yes |
| **ECI1** | Beta-oxidation enzymes | 58.36 | 65.48 | 0.891 | yes |
| **ECI2** | Beta-oxidation enzymes | 50.77 | 38.22 | 1.328 | yes |
| **EHHADH** | Beta-oxidation enzymes | 2.13 | 2.09 | 1.019 | no |
| **ETFA** | Beta-oxidation enzymes | 58.92 | 56.20 | 1.048 | yes |
| **ETFB** | Beta-oxidation enzymes | 60.78 | 73.05 | 0.832 | yes |
| **ETFDH** | Beta-oxidation enzymes | 16.69 | 20.36 | 0.820 | yes |
| **GCDH** | Beta-oxidation enzymes | 9.64 | 10.68 | 0.903 | yes |
| **HADHA** | Beta-oxidation enzymes | 58.87 | 61.67 | 0.955 | yes |
| **HADHB** | Beta-oxidation enzymes | 51.70 | 62.73 | 0.824 | yes |
| **HSD17B10** | Beta-oxidation enzymes | 35.46 | 47.05 | 0.754 | yes |
| **HSD17B4** | Beta-oxidation enzymes | 39.31 | 18.14 | 2.167 | yes |
| **IVD** | Beta-oxidation enzymes | 28.06 | 20.84 | 1.346 | yes |
| **MCAT** | Beta-oxidation enzymes | 9.73 | 9.63 | 1.010 | no |
| **PEX2** | Beta-oxidation enzymes | 30.86 | 17.36 | 1.777 | yes |
| **SCP2** | Beta-oxidation enzymes | 59.30 | 71.17 | 0.833 | yes |
| **SLC25A17** | Beta-oxidation enzymes | 11.49 | 4.45 | 2.582 | no |
| **SLC27A2** | Beta-oxidation enzymes | 0.05 | 0.02 | 2.609 | no |
| **ESRRA** | Lipid sensors | 25.36 | 22.32 | 1.136 | yes |
| **ESRRG** | Lipid sensors | 53.98 | 24.57 | 2.197 | yes |
| **FOXO1** | Lipid sensors | 25.33 | 3.04 | 8.321 | no |
| **FOXO3** | Lipid sensors | 25.66 | 16.26 | 1.578 | yes |
| **KLF15** | Lipid sensors | 5.08 | 3.66 | 1.387 | no |
| **NR3C1** | Lipid sensors | 20.97 | 20.18 | 1.039 | yes |
| **PPARA** | Lipid sensors | 22.69 | 18.37 | 1.235 | yes |
| **PPARD** | Lipid sensors | 21.75 | 3.46 | 6.290 | no |
| **PPARGC1A** | Lipid sensors | 39.72 | 26.94 | 1.474 | yes |
| **INSR** | Repressing | 28.53 | 29.98 | 0.952 | yes |
| **IRS1** | Repressing | 29.31 | 6.08 | 4.824 | no |
| **TXNIP** | Repressing | 36.13 | 23.79 | 1.518 | yes |
| **FABP3** | Carrier | 65.76 | 98.73 | 0.666 | yes |

